# A catalog of genetic variation in the MHC region obtained by whole-genome sequencing of public datasets

**DOI:** 10.64898/2026.12.17.773841

**Authors:** Heloisa S. Andrade, Nayane S. Brito Silva, André Silva Maróstica, Jennifer Eliana Montoya Neyra, Nicolas Vince, Diogo Meyer, Erick C. Castelli

## Abstract

Understanding the genetic architecture and evolutionary history of the MHC region requires investigating HLA alleles within their broader genomic context. However, most available genomic resources do not integrate high-resolution HLA allele calls with phased genetic variation across the MHC. Here, we generated a genomic resource that combines genetic variants, high-resolution HLA alleles calls, and extended MHC haplotypes across diverse human populations. To do so, we analyzed whole-genome sequencing data from 5,352 individuals from the 1000 Genomes Project, the Human Genome Diversity Project, and the Brazilian SABE cohort using a computational pipeline that first remapped reads with hla-mapper to minimize alignment bias, followed by variant calling, read-aware and probabilistic haplotype phasing, and HLA allele reconstruction. The resulting dataset comprises phased SNPs and InDels spanning 3.45 Mb of the MHC, along with allele calls at up to 4-field resolution for 16 classical and non-classical HLA and non-HLA genes within the MHC. All genetic variants are presented using the same coordinates as the GRCh38 reference genome, enabling the integration of MHC variation into genome-wide analyses. Comparisons with independent HLA typing and long-read sequencing datasets supported the accuracy of HLA allele calls and extended MHC haplotypes. We demonstrate the potential of this resource by exploring the relationships between HLA diversity, demographic history, genetic ancestry, and extended haplotype structure. By integrating multiple levels of variation within a common genomic framework, this resource opens new opportunities to investigate MHC diversity and evolution, develop HLA imputation strategies, and interpret disease associations across diverse populations.

## Introduction

Genetic variation at HLA genes, and more broadly variation within the MHC region, plays a central role in shaping immune responses to pathogens and endogenous antigens such as those from tumors ^1,2^. Studying HLA and MHC region variation has been a central theme in medical and evolutionary genetics. From an evolutionary perspective, HLA genes stand out as the most polymorphic genome-wide, displaying an excess of non-synonymous polymorphisms and allele frequencies with an excess of intermediate-frequency alleles, indicating balancing selection ^3–5^. From a medical perspective, many studies have shown that variation within and around HLA genes influences disease outcomes and susceptibility to autoimmune and infectious diseases ^1,6–8^.

This knowledge has by no means eliminated the field’s open questions. A mechanistic understanding of how HLA variation influences disease phenotypes requires identifying causal variants, separating them from those in linkage disequilibrium, and integrating variation with molecular phenotypes such as gene expression. Further, the genetic architecture of diseases remains poorly understood, with existing hypotheses including evaluating the importance of pleiotropic ^9^ and epistatic models^10^. From an evolutionary perspective, open questions include whether selection acts on HLA haplotypes, the timescale over which selection on alleles has taken place, and the degree to which selection varies across geographic regions and populations.

Analyzing large NGS datasets can substantially advance progress on these questions, with the potential to integrate HLA, MHC region, and genome-wide variation. Reliable HLA allele calls placed within the context of phased SNPs that provide extended MHC haplotypes allow the construction of linkage disequilibrium maps, key to efforts to identify causal variants. This haplotypic information can also provide age estimates and inferences about identity-by-descent for MHC haplotypes, shedding light on the timescale of selection and the history of recombination. Integrating intronic and coding variation in HLA genes, achievable through NGS data analysis, allows estimates of allele and lineage ages, another key source of information for understanding how selection has shaped diversification at these loci. Integrating MHC-region polymorphisms from non-HLA genes allows investigation of how selection at HLA genes can contribute to the buildup of deleterious variation in neighboring regions, as an outcome of linked selection. More generally, datasets integrating HLA and genome-wide data allow inferences about selection in the MHC region to be analyzed in a context that controls for demographic history, which is captured by genome-wide variation.

The analyses we describe above require three main features: (a) SNP genotypes in the MHC region must be reliably called and phased; (b) the SNP-level information must be used to identify the HLA alleles present at each locus; (c) finally, the HLA alleles must be placed into extended haplotypes that span the entire MHC region. Here, we use the hla-mapper workflow to produce such a dataset. We show that for two existing resources, the 1000 Genomes (1KG) and the HGDP, hla-mapper can generate accurate HLA allele calls and can place these in extended haplotypes, which are almost always accurate in regions spanning class I or class I HLA loci, and often for the entire region comprising class I and class II. We use base population genetics tests to show that these data are accurate, and make them publicly available as a fully phased VCF file using hg38 as the reference genome, along with allele calls in HLA and non-HLA genes within the MHC.

## Material and Methods

### Cohort description and data extraction

For our analysis of the MHC region, we assembled three datasets: 3,200 individuals from the 1,000 Genomes Project (1KG) ^11^, 828 samples from the Human Genome Diversity Project (HGDP) ^12^, and 1,324 individuals from São Paulo, Brazil, recruited as part of the SABE cohort (Health, Well-being and Aging Study) ^13^. This results in a total of 5,352 individuals, with a read depth of ∼30X. The SABE cohort is deposited at the European Genome-phenome Archive (accession number EGAS00001005052).

We classified samples from the public datasets (1000 Genomes and HGDP) into eight broad geographic groups: Admixed America (AAM), Native America (NAM), Europe (EUR), Africa (AFR), East Asia (EAS), Central South Asia (SAS), Middle East (MEA), and Oceania (OCE) (Supplementary Table 1). We analysed the Brazilian population (BRA) apart from others because it represents the largest dataset for a specific country. Although continental labels are arbitrary and often merge populations that can be quite different, these groupings were useful as a proxy for broad patterns of allele frequencies across geographic scales, and allowed contrasts with previously described allele frequency data.

For each sample, we downloaded the original BAM files and extracted all reads that mapped to the MHC region (hg38, chr6:29700000-33150000). We also extracted unmapped reads because they may contain HLA gene sequences that failed to align. We used the identifiers of each read to retrieve the corresponding pairs from the original BAM file, with samtools. This ensured that we included both reads in each pair, even when one mate aligned outside the MHC region. We refer to this smaller BAM file, containing the reads necessary for our analyses, as the MHC+unmapped BAM.

### Alignment optimization with hla-mapper

hla-mapper version 4^14^ is designed to optimize read alignment and variant and allele calling for the following target genes: *HLA-A*, *-B*, *-C*, *-E*, *-F*, *-G*, *-DRA*, *-DRB1*, *-DPA1*, *-DPB1*, *-DQA1*, *-DQB1*, *-DOA*, *-DOB*, *-DMA*, *-DMB*, *-TAP1*, *-TAP2*, *MICA*, and *MICB*. Using the MHC+unmapped BAM file as input, hla-mapper performs four steps. First, it selects candidate reads mapping to each target gene in the MHC region. Second, once a read is assigned to one or more candidate loci, its divergence is scored with respect to the reference sequences of all known alleles at each candidate locus, and assigned to the gene that yields the lowest divergence score. When alleles from two different loci best match a queried read, the read is ignored in subsequent genotyping steps. Third, locus-assigned reads are realigned against the hg38 reference genome using the locus-specific reference sequence, with adapted parameters to align more divergent sequences. In the final step, the program converts these new alignments into the hg38 reference genome, replacing the old alignment information for the moved reads. The final BAM files contain reads from intergenic regions (not realigned) and realigned reads from the target genes. By identifying the most likely locus of origin and querying all known alleles for each read pair, hla-mapper reduces alignment errors that occur with conventional aligners (e.g., BWA-MEM, bowtie2) and a single-reference genome ^15^, forcing alignment to a specifically selected locus and allele. We will refer to the output BAM produced by hla-mapper as hla-mapper’s BAM.

### Variant calling and phasing analysis

We performed variant calling using the *Genome Analysis Toolkit* (GATK, version 4.5) ^16^. We first used the *HaplotypeCaller* function to call genotypes from hla-mapper’s BAM, generating an intermediate gVCF for each sample. We describe the HaplotypeCaller parameters elsewhere (gembio/mhc_genotype_workflow). Next, we used *DBImport* to combine these individual gVCF files into a single, multi-sample gVCF. Finally, we applied *GenotypeGVCFs* to genotype all samples, producing a multi-sample VCF file that includes all variant calls across the MHC region.

During initial runs, we identified systematic genotyping errors in the HLA class II genes. One example was the presence of homozygous sites detected by GATK when read alignment and inspection in IGV indicated well-balanced heterozygous sites with ∼15X for each allele. We concluded that HaplotypeCaller failed to detect some heterozygous sites. These errors were circumvented by using the “--assembly-region-padding 200” parameter. Supplementary Methods 1 provides further examples of loci with incorrect genotyping, along with respective solutions. Finally, we annotated all variants with their SNP IDs using dbSNP version 157. We retained variants not listed in dbSNP in the dataset without a SNP ID. The complete pipeline, including all parameters used to generate the final dataset, is available at gembio/mhc_genotype_workflow.

To identify potential false variants, we used a two-step approach. First, we identified highly unbalanced heterozygous sites using vcfx checkpl (available at http://www.castelli-lab.net/apps/vcfx) and changed them to missing alleles, thereby reducing false positives. In a second step, we used GATK VQSR, following GATK’s best practices, to evaluate multiple quality metrics to distinguish true variants from artifacts. After both steps, we filtered out variants that did not meet the respective criteria.

In the absence of long-read data, regions harboring structural variants (SVs) often yield incorrect genotype calls, in particular when an individual is heterozygous for a SV, resulting in homozygous calls. We therefore identified regions with high SV rates and masked them in subsequent analyses to avoid reduced genotyping accuracy and phasing errors (see pipeline limitations in the Supplementary Methods 2). Masked regions include the first, second, and fifth introns of *HLA-DRB1* and the second intron of *HLA-DQB1*, both of which harbor large SVs. Despite this masking, we retained all HLA coding regions in our analyses. This masked VCF file serves as input for the phasing of all documented variants.

We phased the full set of called genotypes in the MHC region, from chr6:29700000 to chr6:33150000, delimited by genes *HLA-F* and *HLA-DPB2*, using a two-step approach. First, we used a read-aware phasing strategy, implemented in WhatsHap (version 2.1), to phase heterozygous sites within the same read. We then used *shapeit4* to phase all variants, preserving the segments defined by read-aware phasing. Because *shapeit4* does not support multi-allelic variants, and many variants within HLA genes are multi-allelic, we used *bcftools norm* to split multi-allelic variants in the partially phased VCF into bi-allelic records before running shapeit4. After phasing, we applied *bcftools norm* again to merge the bi-allelic records back into multi-allelic variants.

### HLA allele calls

Unlike other methods, hla-mapper uses a “SNP- and haplotype-first, HLA allele-later” approach. HLA alleles are designated by the sequence obtained by phasing the variants called within a locus. We used *vcfx fasta* and *vcfx transcript* to create two sequences from each HLA locus, for each individual (https://github.com/erickcastelli/vcfx). This creates complete genomic sequences (exons and introns) for class I genes (specifying 4-field alleles) and CDS sequences (specifying 3-field alleles) for class I and II genes. We translated the CDS sequence with EMBOSS Transeq to predict the protein sequence for each locus, providing allotype information (two-field alleles). For *HLA-B* and *HLA-DQB1,* encoded on the reverse strand of chromosome 6, we reversed and complemented the CDS sequence before translation. Next, we compared the sequences (DNA or protein) with those available in the IPD-IMGT/HLA database (Release 3.66, 2026-10). The output file for each HLA gene contains allele names (two, three, or four fields) for all samples, along with the combination of variants that defines an MHC region haplotype provided in a VCF file.

### Population genetics analysis

We use population-genetic analyses with three goals: to perform quality control of the variant, allele, and haplotype calls; to provide an overview of the extent of genetic diversity captured in the dataset; and to illustrate the potential of integrating *HLA* data with its genomic context (i.e., SNP-level variation of genes within the MHC region in regions between *HLA* genes).

We tested for deviations from Hardy-Weinberg Proportions using an exact test ^17^, as implemented in bcftools, with correction for multiple testing and a significance threshold of 5%. Furthermore, we used the one-sided test provided by bcftools to determine whether the deviation was due to excess or loss of heterozygosity.

We computed allele and haplotype frequencies by direct counting. We estimated nucleotide diversity using three different approaches, each suited to different downstream analyses. First, to measure diversity among chromosomes carrying identical HLA-A, –C, –B, –DRB1, and –DQB1 alleles, we used a per-window approach (--window-pi) as implemented in VCFtools, with a window size of 5,000 bp and a step of 1,000 bp. Second, to compare diversity within and between haplotypes, we wrote an R script that counts differences in the VCF file between sample pairs and averages them over the window size. Finally, to interrogate the overall diversity within groups, we used a per-site basis (--site-pi) as implemented in VCFtools, and expected heterozygosity (He) for each locus was estimated using the unbiased estimator of Nei (1987).

We defined HLA haplotypes by combining protein-level (2-field resolution) alleles at five loci (HLA-A, –C, –B, –DRB1, and –DQB1), and computed within-haplotype nucleotide diversity among copies of each distinct haplotype present in two or more chromosomes. We calculated between-haplotype nucleotide diversity by pairwise comparisons between chromosomes carrying distinct haplotypes, excluding singletons. In all cases, we calculated nucleotide diversity in sliding windows for the entire MHC region.

We inferred global and local ancestry in admixed populations using African, European, and Native American populations from the Human Genome Diversity Project (ftp://ngs.sanger.ac.uk/production/hgdp/) as reference populations (Supplementary Table 1). We filtered each subpopulation for Minimum Allele Frequency (MAF >=5%) and for Hardy-Weinberg equilibrium (HWE p-value < 1e-8) using PLINK v1.9. We used KING to identify and remove individuals with relatedness > 0.0884. We also removed admixed individuals in the reference panel by running an unsupervised ADMIXTURE analysis, with a threshold of 95%.

We ran a supervised ADMIXTURE analysis with 2000 bootstrap replicates to infer global ancestry. For local ancestry in the MHC, we used RFMIX2 filtering for posterior probability and retained SNPs with an ancestry-assignment posterior probability greater than 0.95. We classified each individual’s MHC as carrying 0, 1, or 2 copies of African MHC and 0, 1, or 2 copies of Native American MHC.

## Results

### Comparing the HLA allele calls with SANGER sequencing

We compared HLA allele-level calls made using hla-mapper to those obtained by Sanger Sequencing for 1,102 samples analyzed by Gorraud et al. ^18^. Because the Sanger sequencing data are restricted to ARS exons, we converted allele calls to their corresponding P-groups. This step was necessary because new alleles might require nomenclature changes based on SNPs outside the ARS exons. Concordance was 99.2% for *HLA-A*, 99.5% for *HLA-B*, 99.3% for *HLA-C*, 99.1% for *HLA-DQB1*, and 98.5% for *HLA-DRB1*, with an overall concordance of 99.1%. The high concordance observed between hla-mapper and Sanger data supports the accuracy of the variants and alleles.

### Hardy-Weinberg deviation as a quality control of the SNP genotyping

Deviations from Hardy-Weinberg proportions (HWP) can identify sites with possible genotyping errors ^19^. On average, each population showed 0.17% of sites deviating from HWP, with 0.05% due to excess of heterozygosity and 0.12% due to heterozygosity loss. For individual loci, we found that, on average, 0.03%, 0.01%, 0.03%, 0.02%, and 0.01% of sites showed an excess of heterozygotes at *HLA-A*, *-C*, *-B*, *-DRB1*, and *-DQB1*, while showing 0.00%, 0.00%, 0.09%, 0.14%, and 0.09% deviations due to heterozygosity deficit. We found that the rate at which sites within the HLA loci deviated from Hardy-Weinberg proportions was significantly lower than for sites outside the HLA loci (118 out of 126,351 within HLA loci; 4,728 out of 2,711,903 outside HLA loci, p<10^-11). We conclude that SNPs within HLA loci do not show systematic genotyping errors that would cause deviation from HW proportions.

### Comparison with publicly available MHC variant datasets from the 1000 Genomes Project

We next assessed the consistency of the publicly available 1000 Genomes data with the variant calls generated by our pipeline. To this end, we compared the SNP and InDel genotype calls from our final hla-mapper VCF file with the filtered and phased VCF file provided by the 1000 Genomes Project (1kG30xFtr, available at http://ftp.1000genomes.ebi.ac.uk/vol1/ftp/data_collections/1000G_2504_high_coverage/working/20220422_3202_phased_SNV_INDEL_SV/).

First, we examined variant distribution across the HLA loci by comparing cumulative alternative allele frequencies at each genomic position. Many genomic positions across the *HLA-A* gene report alternative allele frequencies only in our hla-mapper dataset, indicating that variants are not reported in the 1000 Genomes VCF (Figure 1). We observe the same pattern across all tested HLA loci (Supplementary Figure 1).

**Figure 1:**
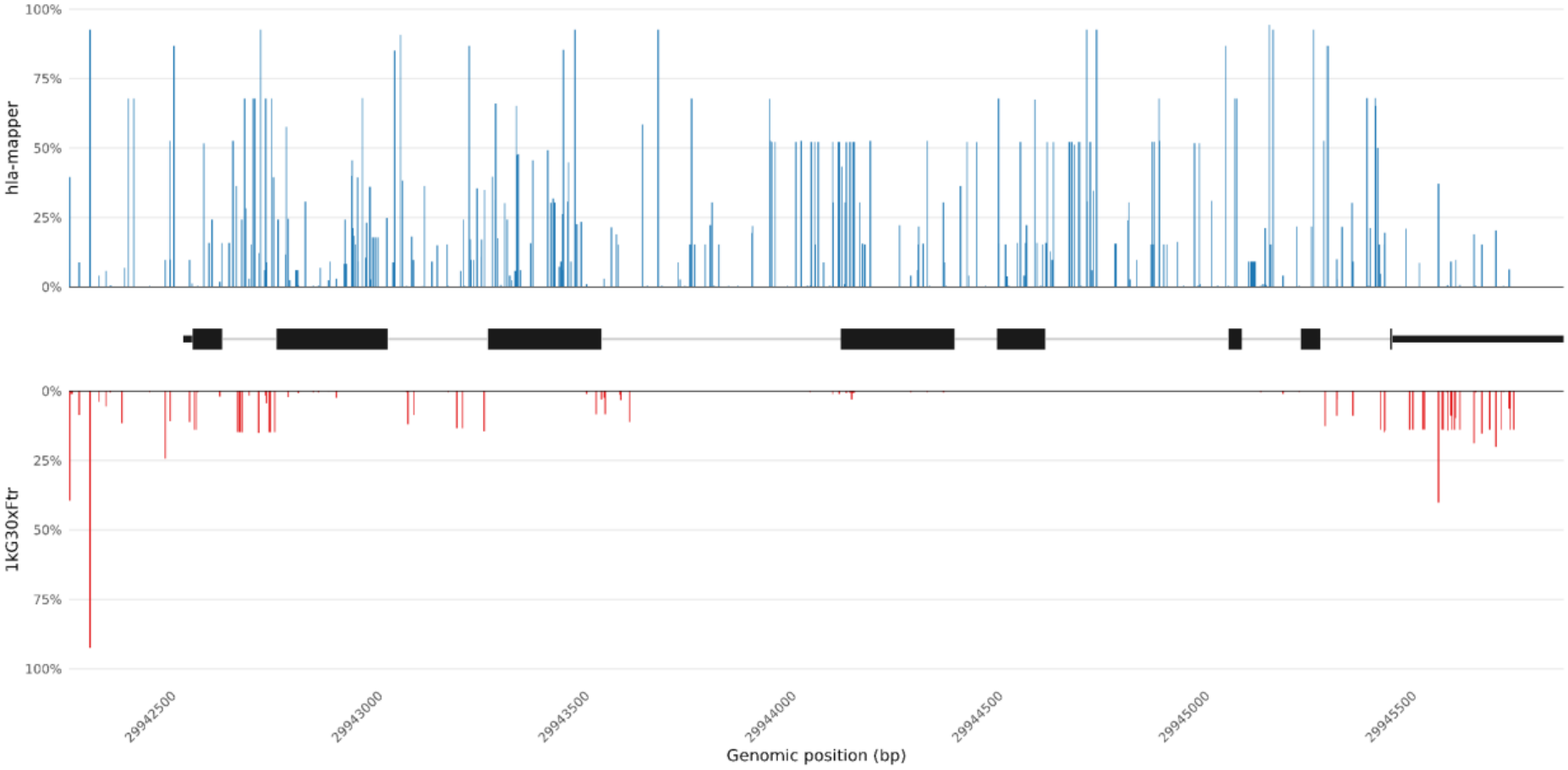
Comparison of alternative allele frequencies per genomic position between hla-mapper and the 1000 Genomes VCF (1kG30xFtr) for *HLA-A*. Bars represent the cumulative frequency of all alternative alleles at each position. The central panel displays the gene structure, with thick rectangles indicating exons, lines indicating introns, and thin rectangles indicating regulatory regions.

Approximately 68% of variants detected by our hla-mapper pipeline were not present in the 1kG30xFtr dataset, while the remaining 32% were present in both datasets; additionally, 22% of variant sites in the 1kG30xFtr dataset were not detected by our method (Table 1). We next evaluated genotype concordance for the overlapping variants. Agreement was generally high, with matching genotypes ranging from 87.6% (*HLA-A*) to 99.7% (*HLA-C*) (Table 1). For *HLA-DQB1* and *HLA-DRB1,* this comparison excludes masked regions with SVs (see pipeline limitations in Supplementary File 2).

**Table 1.** Comparison of variant representation and genotype concordance between datasets, considering only the samples from the 1000 Genomes Project.

| Gene | Polymorphic sites (hla-mapper) | Polymorphic sites (1kG30xFtr*) | Overlapping | Genotype concordance among overlapped variants (%) |
|---|---|---|---|---|
| HLA-A | 428 | 142 | 88 | 87.6% |
| HLA-B | 435 | 155 | 120 | 96.6% |
| HLA-C | 409 | 93 | 68 | 99.7% |
| HLA-DRB1 | 563 | 256 | 144 | 79.2% |
| HLA-DQB1 | 772 | 423 | 417 | 96.3% |

\*1kG30xFtr: filtered high-coverage phased variant panel from the 1000 Genomes Project (available at http://ftp.1000genomes.ebi.ac.uk/vol1/ftp/data\_collections/1000G\_2504\_high\_coverage/working/20220422\_3202\_phased\_SNV\_INDEL\_SV/).

In conclusion, we identify two major shortcomings of the publicly available 1000 Genomes VCF file (1kG30xFtr). First, most variants are missing (68%). Second, although most shared variants are concordant, some were misgenotyped (Table 1).

### Haplotype structure of the MHC region

Our hla-mapper pipeline generated a phased VCF file for the entire 3.45Mb MHC region, integrating HLA allele calls into the haplotypes of each individual. Haplotype inference uses read-backed SNP phasing (mostly restricted to variants within HLA loci) with whatshap ^20^ and statistical phasing with shapeit ^21^. Given the importance of haplotype-level variation for both medical and evolutionary investigation of the MHC, we assessed the reliability of inferred haplotypes.

First, for 14 offspring samples from trios in the Human Pangenome Reference Consortium (HPRC) data release 2 for which phase can be established based on segregation and long-read sequencing, we compared known and inferred haplotypes. To compare each truth with its estimate, we tested concordance across four regions defined by grouping classic HLA genes: i. from *HLA-A* to *HLA-B*, ii. *HLA-C* to *HLA-B*, iii. *HLA-DRB1* to *HLA-DPB1*, and iv. *HLA-A* to *HLA-DPB1*. We defined matching regions as those in which fewer than 3% of phased segments or sites were flipped (i.e., incorrectly phased) relative to the known haplotype. We defined a sample’s error rate as the sum of genomic segments corresponding to micro-errors relative to the length of the evaluated region. We defined the concordance rate as the proportion of samples classified as concordant using this threshold (Figure 2).

**Figure 2:**
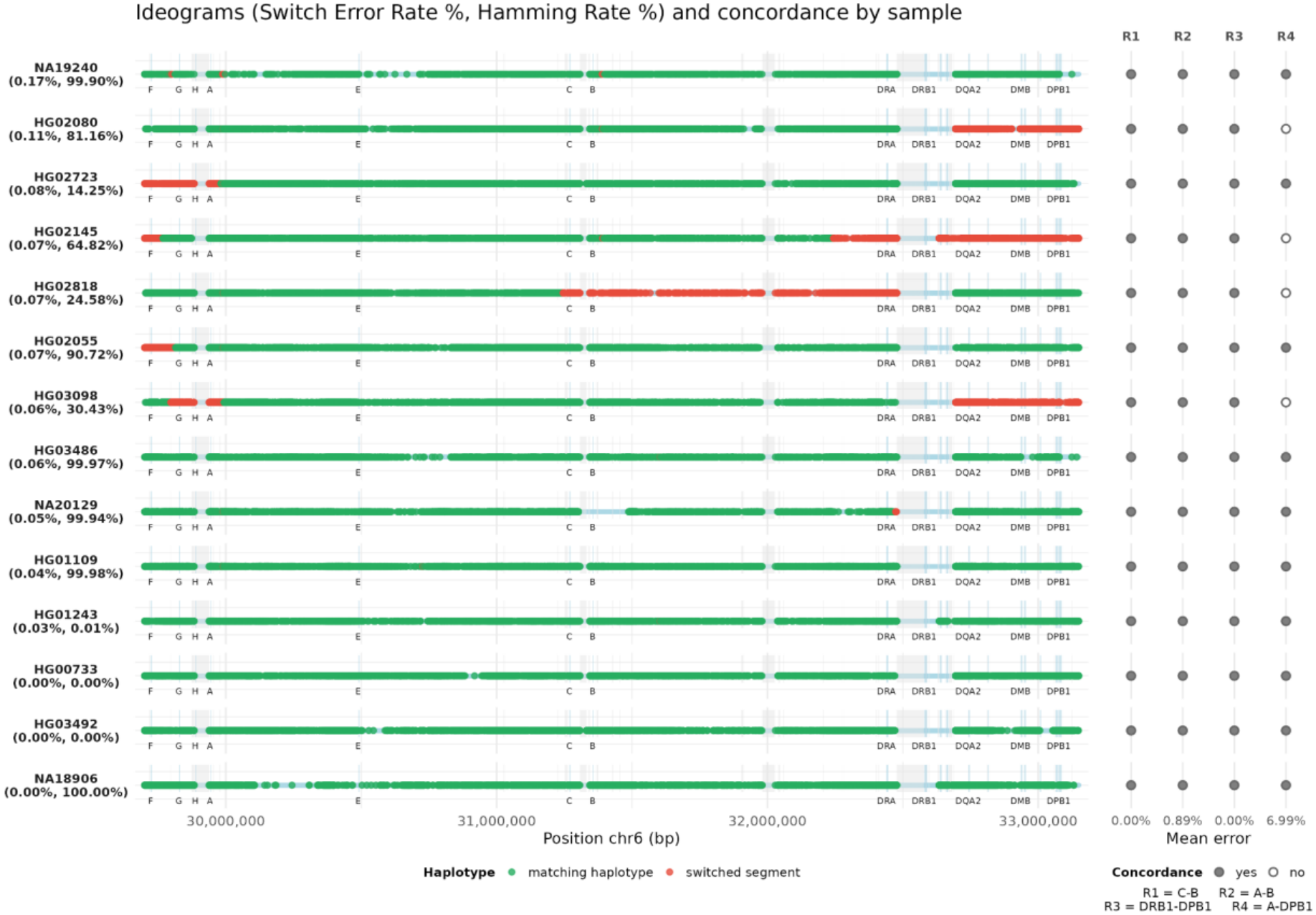
Phasing concordance between known and inferred haplotypes, by sample and region. The 14 HPRC samples are ordered by decreasing switch error rate (SER), showing the MHC ideograms and the positions of their micro-errors. The right panel shows each sample’s concordance across four regions: R1 (0.089 Mb), from *HLA-C to HLA-B*; R2 (1.415 Mb), from *HLA-A to HLA-B*; R3 (0.508 Mb), from *HLA-DRB1* to *HLA-DPB1*; R4 (3.145 Mb), from *HLA-A* to *HLA-DPB1*. The error rate of a sample represents the sum of the genomic segments corresponding to micro-errors, relative to the length of the region being evaluated. A sample is considered concordant in a region when this error rate is below the 3% concordance threshold. In the right panel, filled and open dots indicate concordant and non-concordant samples, respectively. In the left panel, green blocks indicate the predominant matching haplotype and red the switched segments. The mean error reported for each region is the arithmetic mean of this per-sample error rate across all samples, including concordant ones. To address missing information in masked regions, we subtracted the genomic size of masks from the four intergenic and MHC regions when needed.

Shorter regions (between *HLA-B* and *-C*, 0.089 Mb) were correctly phased for all 14 samples. The longest region, spanning the entire 3.145 Mb block between *HLA-A* and *-DPB1,* was correctly phased in 71% of the samples. However, although this long haplotype contained phasing errors, the error rate (i.e., the average proportion of regions with incorrect phasing) was on average only 7%, mostly due to four samples with high error rates (13.9%, 15.0%, 23.6%, and 40.8%). Overall, these results show that it is possible to integrate HLA allele calls into fully phased VCF files of the MHC region, with high accuracy for regions of up to 3.145 Mb. For accurate phasing of the entire region in all samples, however, long-read sequencing is likely necessary.

### Comparison to allele frequencies of public dataset

Although the dataset we provide is unique in its integration of HLA and MHC region variant information across multiple populations, it has more restricted sampling than resources such as the Allele Frequency Net Database (AFND) and data generated by the International Histocompatibility Working Group (IHWG). We therefore examined whether the allele frequency estimates we provide agree with these established resources.

We first compared our hla-mapper dataset with the sets of universally frequent (allele frequency (AF) > 10–20%) and universally very frequent (AF > 20%) alleles reported by Sanchez-Mazas & Nunes ^22^. The most common alleles reported by Sanchez-Mazas and Nunes were also among the most frequent in our analyses. All 59 alleles they reported were present in our resource, and none were rare. We observed frequent alleles at frequencies of at least 1% and very frequent alleles at frequencies of at least 5%. Together, these results indicate that our resource captures the main features of common HLA variation, despite differences in sample size and geographic coverage between the two studies.

We also compared allele frequencies from three 1KG populations in our dataset with independent, related populations available in the AFND. Specifically, we compared GBR (British in England and Scotland, n=91) with AFND data for England North West (n=298), MXL (Mexican Ancestry from Los Angeles, n=97) with AFND data for Mexico City Mestizo pop 2 (n=234), CHS (Southern Han Chinese, n=163) with AFND data for China Hubei Han (n=3,732), and LWK (Luhya in Webuye, Kenya, n=99) with AFND data for Kenya, Nyanza Province, Luo tribe (n=100). Considering all alleles observed in at least one of the two datasets, allele frequencies were positively correlated in all three comparisons (r=0.77 for GBR, n=176 alleles; r=0.89 for MXL, n=195 alleles; r=0.96 for CHS, n=257 alleles; and r=0.88 for LWK, n=143 alleles) (Figure 3). Of these, 93, 116, and 109 alleles were shared between each 1KG population and its corresponding AFND population for GBR, MXL, and CHS, respectively. Thus, despite differences in sample size and population sampling, the most frequent alleles were shared between datasets and occurred at comparable frequencies in the corresponding independent AFND populations.

**Figure 3.**
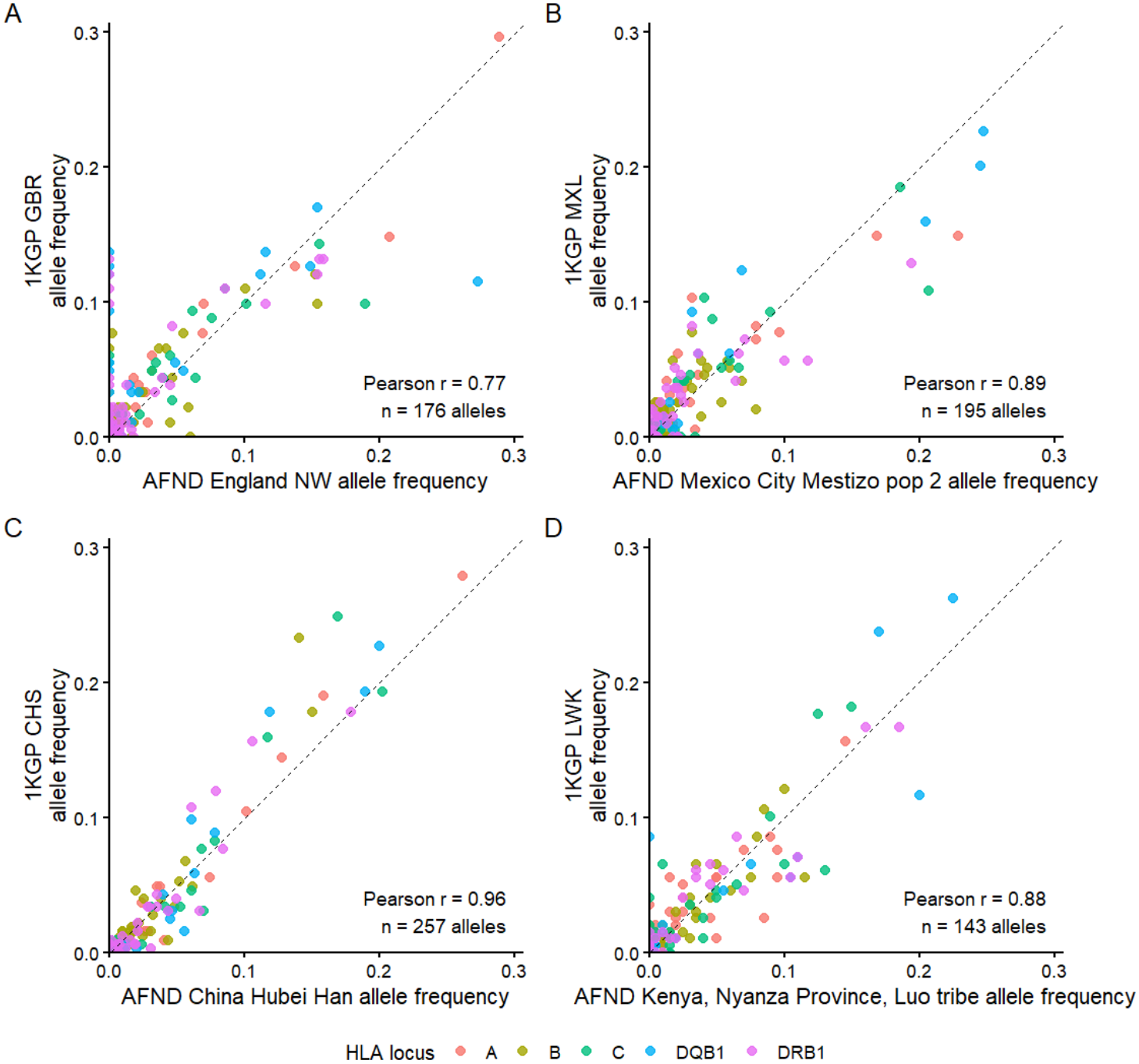
Comparison of *HLA* allele frequencies between 1KG and AFND populations. Scatter plots comparing allele frequencies for five *HLA* loci in (A) GBR, (B) MXL, (C) CHS, and (D) LWK and their corresponding AFND populations. Each point represents an allele, colored by *HLA* locus. We included all alleles observed in at least one of the two datasets, assigning a frequency of zero to alleles absent from the other dataset.

### Discovery of new alleles with the hla-mapper 4 pipeline

Some of the alleles we identified did not match any alleles described in IPD-IMGT/HLA version 3.66 (2026-10). For all genes, new alleles contribute to less than 1% of the cumulative frequency, with the highest rate in *HLA-DMB* (0.53%), and most occurred as singletons (n=206; 80.8% of all new alleles) or doubletons (n=30; 11.8% of all new alleles) (Supplementary Table 2). New alleles in classical genes are singletons or doubletons, except in *HLA-DRA* and *HLA-DRB1*, where four individuals shared the same new allele. Among classical genes, potentially new alleles are distributed across all groups, with many detected in the Brazilian population, especially in *HLA-A*, *HLA-DRB1*, *HLA-DQB1*, and *HLA-DPB1*.

In contrast, 17 alleles are present more than twice (or in more than two copies) in non-classical genes, mostly in *HLA-DMA* (4 alleles), *HLA-DMB* (3 alleles), and *HLA-F* (4 alleles). Because some low-frequency variants may reflect sequencing or genotyping errors rather than true novel alleles, we manually inspected a subset of new non-classical alleles (count >= 5) and found no evidence of incorrect allele calls. These alleles were checked using the Basic Local Alignment Search Tool (BLAST) to identify motifs different from previously described alleles, and visualized in IGV (the hla-mapper’s BAM’s) to assess whether the variants were real (i.e., balanced and supported by high coverage). We confirmed all nine alleles as possible new ones (Supplementary Table 3), and none were related to classical *HLA* genes. We observed eight of these nine alleles exclusively in non-European populations (Supplementary Table 3). Therefore, we cannot rule out additional true novel alleles among the alleles not individually verified, including some in classical *HLA* genes.

We also checked how many variants identified in our analyses were present in dbSNP (version 157). Within HLA genes (*A*, *B*, *C*, *E*, *F*, *G*, *DRA*, *DRB1*, *DQA1*, *DQB1*, *DPA1*, *DPB1*, *DOA*, *DOB*, *DMA*, and *DMB*), only 15 out of 1,174 variants (1.3%) in the coding regions, and 85 of 5,985 variants (1.6%) across the entire genomic sequence are not present in the database. Outside the HLA genes, but within the MHC region, 128,892 variants are present, of which 1,354 (1.1%) lack an SNPID.

### Disentangling demographic history and selection

The hla-mapper pipeline integrates both HLA allele calls and variant information throughout the MHC region. This resource can be explored to understand the distribution of variation in the region, the age of multi-locus HLA haplotypes, and to study patterns of population differentiation in a comparative context, contrasting HLA and non-HLA regions.

### Genetic diversity in the MHC locus and HLA genes

Our integrated dataset of *HLA* genes and genomic variation lets us disentangle selection from demographic history. We calculated nucleotide diversity (π) across the non-MHC portion of chromosome 6, and the expected heterozygosity (He) of classical *HLA* loci (*HLA-A*, *-B*, *-C*, *-DRB1*, –*DPB1*, *-DQB1*) at the allele level for each population (Figure 4). Across all populations, π and He show a positive correlation (Pearson’s r = 0.52, p < 0.001), with nucleotide diversity varying systematically by continental-level ancestry: Native American populations have the lowest π values, while African and African-admixed populations (ASW and ACB) have the highest, consistent with the out-of-Africa serial founder effect ^23^. By contrast, HLA heterozygosity remains high (He > 0.8) across nearly all populations, except Native Americans. The Brazilian cohort (SABE) showed heterozygosity ∼0.9, higher than most populations.

**Figure 4.**
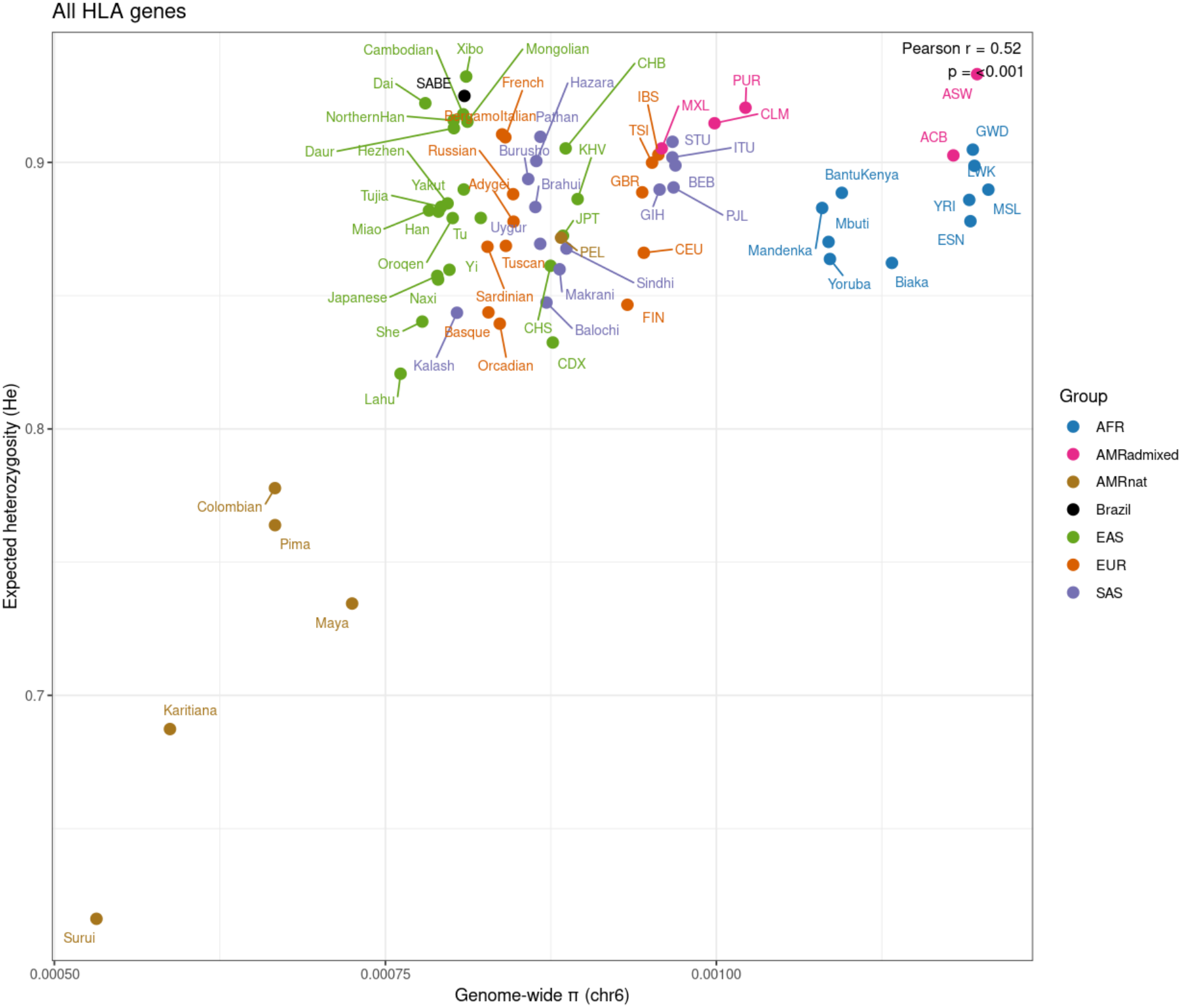
Correlation between genomewide nucleotide diversity (π), reflecting demographic history, and expected heterozygosity (He) of classical HLA genes (HLA-A, B, C, DRB1, DQB1, DPB1) in populations with at least 10 individuals from multiple continental groups (African, European, Native American, Admixed American, East Asian, and South Asian). The correlation is moderate (r = 0.52), but nucleotide diversity shows grouping within continental groups, and all populations have high He (>0.8), except the Native American group. When we exclude Native Americans and Brazil, the correlation is 0.22.

We next examined the relationship between nucleotide diversity and heterozygosity within each continental group to test whether the observed correlation holds at a finer geographic scale. The strength and direction of the correlation varied considerably between groups: Native Americans showed the strongest correlation, followed by South Asians and Africans. East Asians, Europeans, and admixed Americans showed no correlation (Figure 5). This heterogeneity may reflect differences in each group’s demographic history (the intensity of bottlenecks, founder effects, and admixture) and in the number and diversity of populations sampled per group.

**Figure 5.**
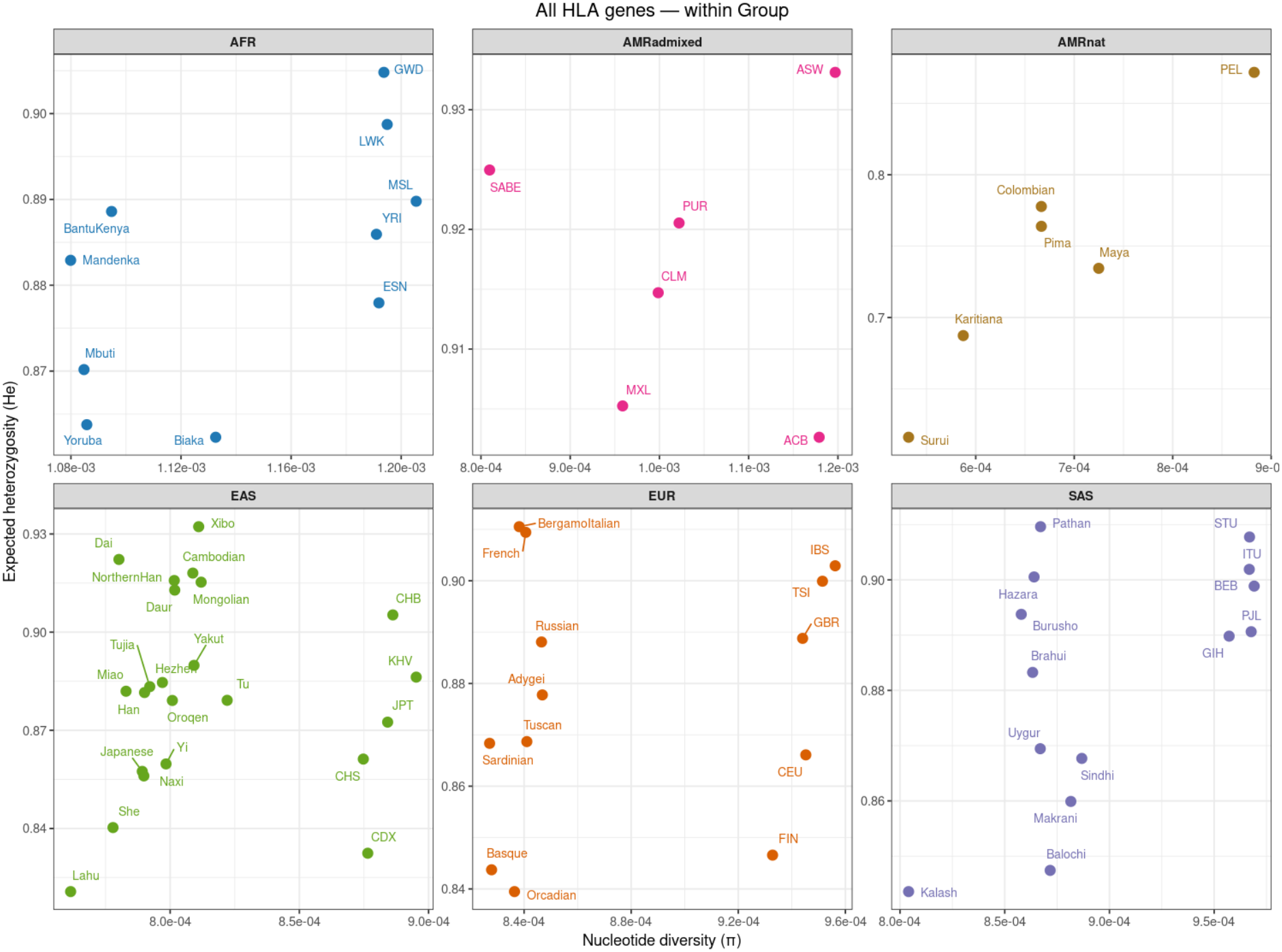
Correlation between genomic nucleotide diversity (π) and expected heterozygosity (He) of classical HLA genes (*HLA-A*, –*B*, –*C*, *-DRB1*, *-DQB1*, *-DPB1*) in populations with at least 10 individuals, stratified by continental group.

These analyses illustrate the importance of being able to simultaneously analyze a genomewide dataset, capturing demographic history, and HLA loci. Our correlation analysis shows that demographic history accounts for part of HLA variation, that selection on HLA has considerably reduced the differences among regions in levels of diversity, as compared to the contrasts we see in genomewide data, and that the effect of demography on HLA variation varies among continental regions.

### Admixed populations: HLA diversity and ancestry

Our resource includes admixed populations from the American continent, most of which are from the 1000 Genomes Project (African Caribbeans, Americans of African Ancestry in USA, Mexican Ancestry from Los Angeles USA, Puerto Ricans, and Colombians).

To illustrate the power of integrating ancestry analyses with investigations of HLA allele distributions, we explored allele frequency distributions across groups stratified by different ancestry criteria. When selecting known African-associated alleles (HLA-A*23:01, B*15:03, B*53:01, C*17:01, DRB1*03:02, and DRB1*15:03), we observed higher frequencies in admixed populations with greater global African ancestry contribution (ACB and ASW) (Figure 6a,6b). When we stratified admixed individuals by quartiles of global African ancestry (Figure 6c), the fourth quartile (highest African ancestry) showed markedly higher frequencies of these alleles than the lower quartiles. This pattern was even more pronounced at the MHC locus when examining local ancestry (Figure 6d): allele frequency increased with the number of African copies an individual carries of the MHC region (0, 1, or 2), as inferred with local ancestry analyses. These findings show how integrating global and local ancestry with HLA allele distribution can inform studies where ancestry-linked genetic modifiers matter, such as in medical research on disease susceptibility or transplant matching.

**Figure 6.**
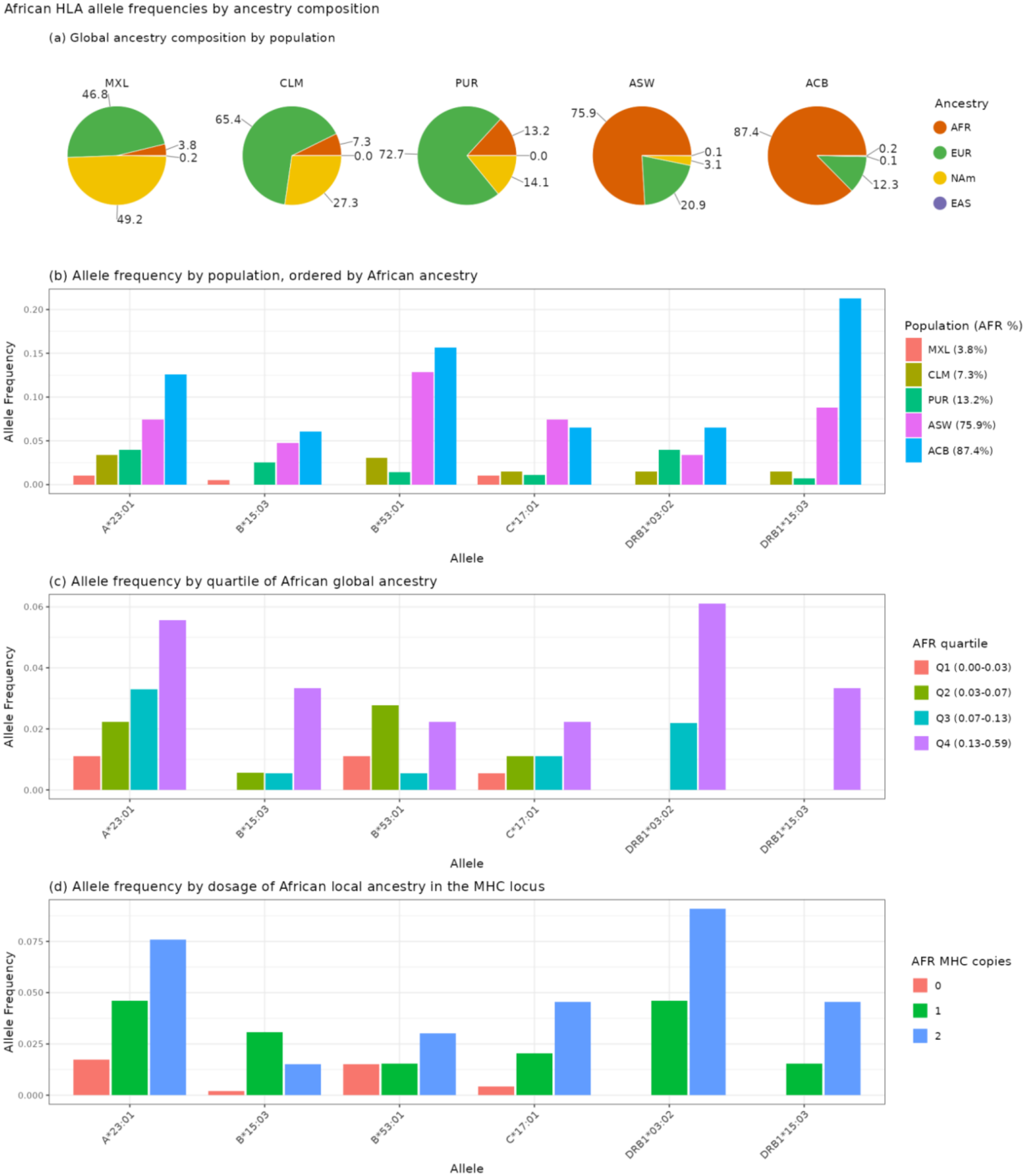
African HLA allele frequencies by ancestry composition. (a) Global ancestry composition by populations from the 1000 Genomes Project. Allele frequency of HLA alleles that are common in the African continent (HLA-A*23:01, B*15:03, B*53:01, C*17:1, DRB1*03;02, and DRB1*15:03) in: b) Allele frequency by population, ordered by African ancestry in admixed populations (ACB: African Caribbeans, ASW: Americans of African Ancestry in USA, MXL: Mexican Ancestry from Los Angeles USA, PUR: Peruvians, and CLM: Colombians), c) Allele frequency by quartile of African global ancestry (Q1 less African to Q4 more African), and d) Allele frequency by dosage of African in the MHC locus (without African ancestry: 0, with one copy of African ancestry: 1, homozygous for African ancestry: 2).

Similar to the African alleles, we found that 16 Native American-informative alleles following Single et al. ^24^ exhibited a significant gradient that increases with the proportion of ancestry in Native American individuals from the 1000GP (Supplementary Figure 2).

### MHC haplotypic structure

An important question for both transplantation and evolutionary inferences is whether MHC region haplotypes defined by classical HLA loci are also identical in all the other genes in the MHC region. With the current dataset, we can test this by comparing haplotypes defined by their *HLA-A*, *-C*, *-B*, *-DRB1*, and *-DQB1* alleles across the entire MHC region. For a set of common haplotypes, which are known to be more reliably inferred, we estimated nucleotide diversity (π) within and between haplotypes. We found that chromosomes sharing the same HLA haplotype consistently yielded markedly lower π values than comparisons between distinct haplotypes (Figure 7). Although lower diversity throughout the MHC region for haplotypes defined by HLA loci is expected, the result indicates that phasing error is rare, since incorrect haplotype estimation in regions between HLA loci would increase within-haplotype diversity. Importantly, the genetic homogeneity across the entire MHC region for most haplotypes defined by the HLA alleles at 5 classical loci supports the hypothesis that sharing haplotypes at HLA implies identity by descent of the entire MHC region.

**Figure 7:**
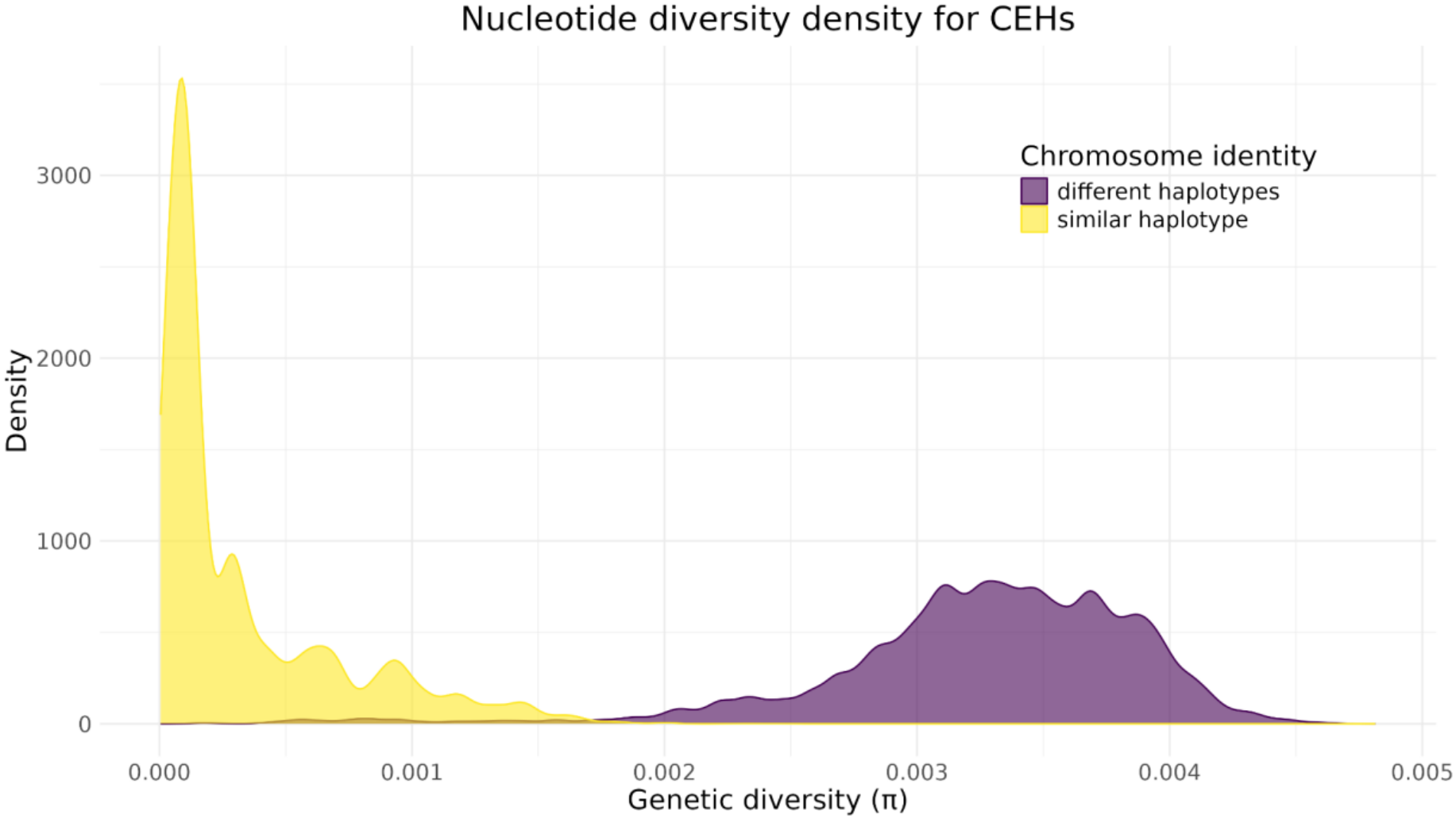
Nucleotide diversity (π) density for chromosomes carrying the same versus different common haplotypes. The density plot shows the distribution of π for chromosomes that share the haplotype (yellow) and between chromosomes that carry different haplotypes (purple).

However, the multimodal pattern in the within-haplotype diversity density (yellow distribution in Figure 7) could raise questions about the IBD hypothesis based on the overall pattern. To test whether this variation reflects different evolutionary histories or inaccurate haplotype phasing, we examined within-lineage diversity among frequent haplotypes. To illustrate this analysis, we quantified nucleotide diversity for two common haplotypes: A*02:01+C*07:02+B*07:02+DRB1*15:01+DQB1*06:02 (frequency of 1.3% in Europeans) and A*03:01+C*07:02+B*07:02+DRB1*15:01+DQB1*06:02 (2.3% frequency in Europeans) (Figure 8). For the 31 copies of the A*03:01 recombinant haplotype, there is virtually no genetic variation in the entire region between *HLA-A* and –*DQB1*. In contrast, the 18 copies of the A02:01 recombinant are not identical between *HLA-A and –C*, with a peak near *HLA-E*, a known recombination hotspot. These within-haplotype landscapes are informative about haplotype age and shed light on the history of events that originated them. The hla-mapper resource provides phased VCF files, which allow haplotype-based analyses of the MHC region to be extended across populations.

**Figure 8:**
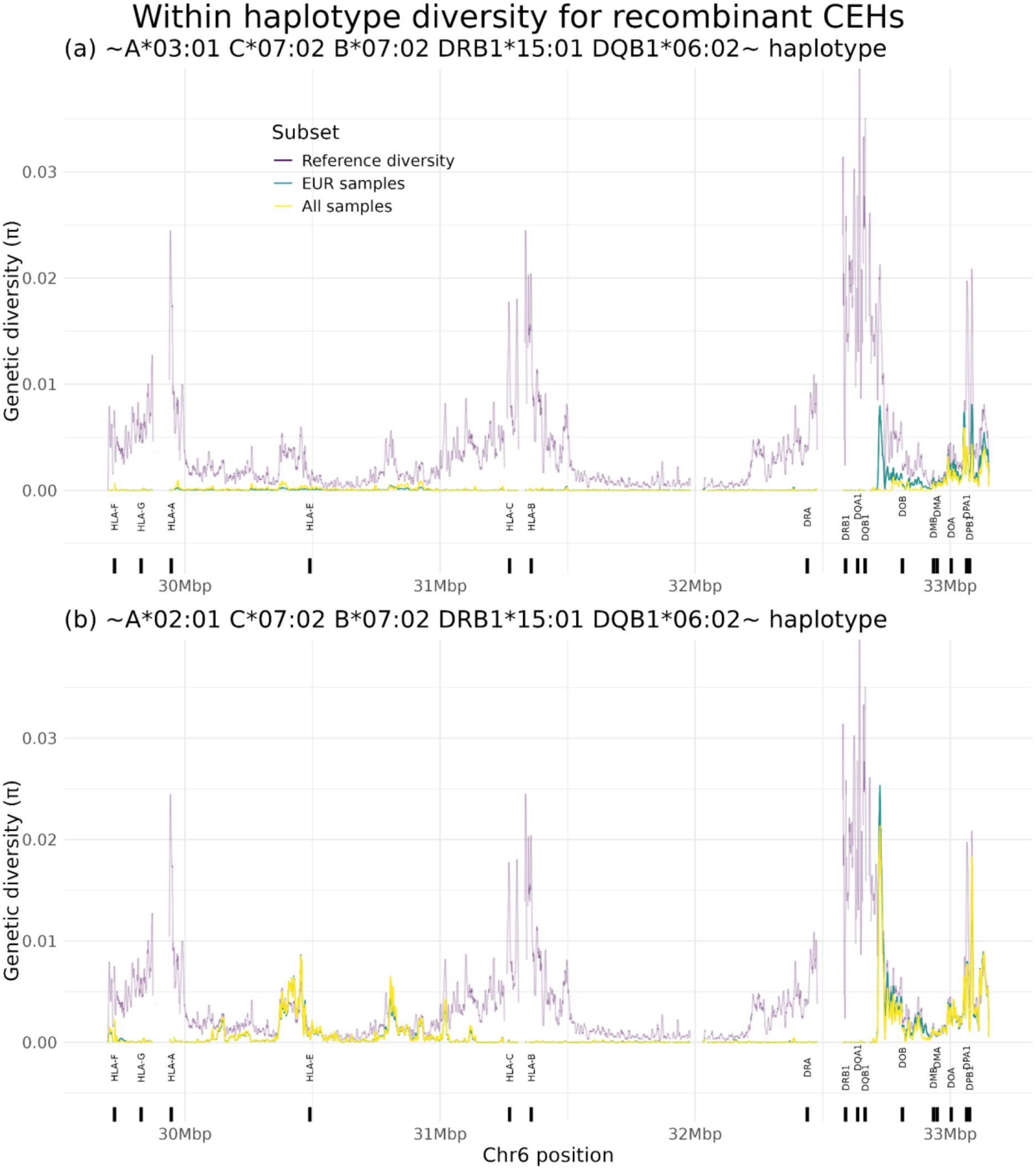
Nucleotide diversity (π) across a section of the MHC region in chromosome 6. (a) Diversity profile for chromosomes carrying the A*03:01 C*07:02 B*07:02 DRB1*15:01 DQB1*06:02 haplotype. (b) Diversity profile for chromosomes carrying the A*02:01 C*07:02 B*07:02 DRB1*15:01 DQB1*06:02 haplotype. In both panels, the purple line shows the average π for all haplotypes in the dataset, the green line shows π among European chromosomes carrying the focal haplotype, and the yellow line shows π among chromosomes carrying the focal haplotype across all geographic regions.

### Data formats and access

We provided the whole pipeline used in the analysis on GitHub: gembio/mhc_genotype_workflow.

The HLA allele calls for all samples from 1000 Genomes, HGDP, and SABE are organized in Supplementary Data 1, available for download. Each tab in the spreadsheet contains information for a different number of fields: two-, three-, and four-field. Two– and three-field data are provided for all *HLA* genes; however, four-field data lack information for *HLA-DRB1*, *HLA-DQB1*, and *HLA-DQA1*.

In the allele data, a column called “haplotype” indicates whether the alleles are on chromosome 1 (h1) or chromosome 2 (h2). Therefore, you can get the full haplotype information and check, for each individual, which HLA alleles are on each chromosome across all genes.

We also provide the compressed, phased VCF file for the MHC locus (chr6:29700000 – 33150000) used to call alleles and haplotypes. The VCF includes all SNPs and indels in *HLA* genes, intergenic regions, and other genes in the MHC (excluding the regions we suppressed due to structural variants). For phase information, all alleles from the first vector (h1) are present in the left chromosomes, and h2 alleles are in the right chromosomes. The VCF and the allele calls are available for download in the ‘resource_files’ directory of the GitHub repository gembio/mhc_genotype_workflow.

## Discussion

The MHC locus is a critical region for the immune system and has known medical importance. HLA genes within the MHC are implicated in susceptibility to neoplasms and autoimmune diseases, outcomes of viral infections, and donor–recipient compatibility for transplantation ^1,2,6,25^. This region carries well-documented signatures of balancing selection and has the highest levels of polymorphism in the genome ^4,26^. Its high polymorphism, sequence similarity among paralogous genes, and structural variants pose substantial challenges for short-read sequencing analysis, often causing read misalignment and variant calling errors ^15^. Consequently, the MHC region is frequently excluded from genome-wide analyses, or is incompletely described in large genomic datasets ^27^. In the genetics community, it is common to see disease association studies exclude the MHC region from analysis.

The resource described in this paper provides open access to SNP/InDel, high-resolution HLA alleles, and haplotype information for two widely used public datasets: the 1000 Genomes Project and HGDP ^11,28^. Additionally, a large, highly admixed sample from Brazil is also analyzed and made available (SABE) ^13^. While the 1,000 Genomes Project already provides reliable allele calls for five classical *HLA* alleles (*HLA-A*, *-B*, *-C*, *-DRB1* and *-DQB1*), our resource extends the typing to a total of 16 loci: *HLA-A*, *-B*, *-C*, *-E*, *-F*, *-G*, *-DRA*, *-DRB1*, *-DPA1*, *-DPB1*, *-DQA1*, *-DQB1*, *-DOA*, *-DOB*, *-DMA*, *-DMB,* including non-classical loci, and incorporating HGDP and SABE samples for which HLA alleles calls are not available. We report alleles at a four-field resolution for class I and three-field resolution for class II genes (see limitations in Supplementary Methods 2). Importantly, these calls are integrated with phased SNPs and InDels across the MHC region, enabling the investigation of HLA alleles within their broader genomic and haplotypic context. This integration makes our dataset the first publicly available resource to provide this combination of information at this scale. The integration of high resolution HLA allele calls, MHC region SNP variation, and genomewide SNP data, was achieved through a combination of the following steps: 1) alignment optimization (multireference strategy) to minimize cross-alignments and unmapped reads within *HLA* genes, 2) detection of SNPs and InDels using hg38 as the reference genome, 3) physical phasing when possible and statistical phasing to obtain complete haplotypes, and 4) reconstruction of the full sequence of each individual based on these variants, enabling the generation of both SNP– and allele-level HLA data. Although we made the full MHC locus VCF file available, we applied alignment adjustments and optimizations only to the HLA genes. The alignment in intergenic loci may remain the same as in the original data.

The resulting dataset is reliable at the allele, variant, and haplotype levels. At the allele level, our calls showed 99.1% concordance with Sanger-based typing in a subset of 1,102 samples from the 1000 Genomes Project ^18^. At the variant level, sites within HLA genes deviated from Hardy–Weinberg proportions significantly less often than sites elsewhere in the MHC, reflecting realignment within HLA genes using hla-mapper, and only 1.4% of variants within HLA genes are absent from dbSNP. Moreover, 68% of the variants we detected in five classical *HLA* genes (*HLA-A*, *-B*, *-C*, *-DRB1*, and *-DQB1*) are absent from the filtered 1000 Genomes call set (1kG30xFtr) provided by the consortium, although nearly all are catalogued in dbSNP. This indicates that they are known variants lost by genome-wide pipelines not suited to the MHC region rather than artefacts of our method.

The MHC haplotypes showed 100% concordance with 14 gold-standard samples from the HPRC ^29^ for the intergenic regions within class I (HLA-A to HLA-B, and HLA-C to HLA-B) and within class II (*HLA-DRB1* to *HLA-DPB1*), supporting the reliability of our approach for reconstructing haplotypes within each HLA class. Although concordance decreased to 71% of samples for haplotypes spanning the interval between the two classes, from *HLA-A* to *HLA-DPB1*, they showed low error rates, with a mean of 6.99%. The lower concordance across this extended interval reflects the challenges of long-range phasing using short-read sequencing, where statistical phasing is required to connect distant variants. Furthermore, excluding structural variant regions to avoid genotyping errors may reduce the information available for haplotype reconstruction, forcing the use of statistical phasing to connect the regions. Future integration of long-read sequencing data could address these limitations by improving structural-variation resolution and providing additional information for long-range phasing across the MHC. Currently, some groups are working on strategies for full MHC assemblies, which usually rely on detecting phased heterozygous sites (considering the sequence and methylation status), separating reads by haplotype, and assembling with different methods (e.g., Flye or HiFiASM) ^30,31^. While this strategy usually works for samples that are completely homozygous or have several heterozygous sites, it may produce unreliable results in samples that are homozygous across large segments but heterozygous in others, or when using the hg38 reference for read alignment because it misrepresents structural variants. We have not used long-read data to phase our variants because only a fraction of the samples we have processed include this data, and the goal here was to generate reliable variant and haplotype data using a single framework.

Other existing methods can also generate reliable HLA allele calls from NGS data. We show that HLA-HD ^32^ and PolyPheMe provide allele calls with an overall agreement of 98% with the calls from hla-mapper. At two-field resolution, comparison with the published genotypes inferred with PolyPheMe at Abi-Rached et al. ^33^ of 2,568 (available at http://ftp.1000genomes.ebi.ac.uk/vol1/ftp/data_collections/HLA_types/) showed concordance rates of 99.1% for *HLA-A*, 98.7% for *HLA-B*, 99.1% for *HLA-C*, 98.6% for *HLA-DQB1*, and 98.4% for *HLA-DRB1.* Comparison with three-field genotypes generated using HLA-HD for 3,194 samples extended the evaluation to 16 HLA loci (HLA-A, –B, –C, –E, –F, –G, –DPA1, –DPB1, –DQA1, –DQB1, –DRA, –DRB1, – DOA, –DOB, –DMA, and –DMB), including non-classical genes, with concordance rates ranging from 98.7% for *HLA-DRB1* to 99.8% for *HLA-DRA* (Supplementary Data 2). Nevertheless, this resource extends these approaches in several ways. First, it covers more *HLA* loci than the Sanger and Abi-Rached et al. datasets. Second, unlike other HLA typing methods such as HLA-HD, it provides an integrated phased VCF spanning the entire MHC region (haplotype information), including intronic variation. Reconstructing phased sequences also resolves certain cases of allele ambiguity that remain in exon-based typing approaches. Finally, it is based on a larger dataset that includes admixed individuals.

Identifying potentially novel HLA alleles also highlights gaps in characterizing HLA diversity across genes and populations. A higher proportion of these alleles was observed in non-classical HLA genes, which have received less attention than classical genes, particularly in clinical settings such as transplantation. For example, classical HLA genes are included in allele-match searches for transplant compatibility and have well-established HLA typing protocols ^34,35^, which contributes to their higher representation in the IPD-IMGT/HLA. Eight of the nine more prevalent new alleles that were manually checked were always found in underrepresented groups, such as African, admixed, or Asian populations. This is consistent with the known overrepresentation of European alleles in the IPD-IMGT/HLA database compared with others ^36^ and suggests that some populations with fewer sequenced individuals (especially compared with European populations) may harbor novel HLA alleles that remain to be described. Although these observations may reflect differences in sample size and population composition, they reinforce the importance of including diverse populations and less extensively characterized HLA genes to expand current allele catalogs.

The SNP-to-haplotype integration in a single phased dataset enables more comprehensive analyses, from fine-mapping to haplotype reconstructions, and may serve as a valuable reference update for MHC-region studies across diverse human populations. In evolutionary studies, nucleotide diversity can be combined with allelic heterozygosity to investigate demography and selection.

At the haplotype level, chromosomes sharing common five-locus HLA haplotypes were nearly identical across the MHC, supporting identity by descent of entire MHC haplotypes. The phased MHC haplotypes also allowed us to relate HLA alleles to local ancestry in the admixed populations of the 1000 Genomes Project. Alleles associated with African and Native American populations were more frequent in individuals carrying at least one copy of the corresponding ancestry in the MHC.

Despite being one of the genomic regions most strongly associated with human diseases, the MHC remains challenging to investigate through genome-wide association studies (GWAS) and is frequently excluded from these analyses ^27^. Its extensive polymorphism and structural complexity complicate variant detection, particularly when relying on a single reference genome. Even when reliable genotypes are available, the high density of polymorphic sites and complex linkage disequilibrium patterns make association signals difficult to interpret. Our approach addresses some of these challenges by calling variants in the context of the hg38 reference genome and using their phased genotypes to reconstruct *HLA* alleles. This allows SNPs, InDels, and HLA alleles to be analyzed within a common genomic framework, facilitating their incorporation into genetic association studies.

To illustrate the utility of this resource, we examined the previously reported relationship between the multiple sclerosis-associated variant rs3135388-A and *HLA-DRB1*15:01* ^37,38^. We recovered strong linkage disequilibrium between these variants in Europeans (r²=0.939). However, this relationship was population-specific. In East and South Asians, rs3135388-A was present in only 5.7% and 19.3% of *DRB1*15:01* haplotypes, respectively, while it was 97.31% among Europeans (Supplementary Table 4). Furthermore, extending the analysis to *HLA-DQB1* showed that *HLA-DQB1*06:02* was the predominant allele on *rs3135388-A-DRB1*15:01* haplotypes across the populations evaluated, consistent with the previously reported multiple sclerosis risk haplotype ^39,40^ (Supplementary Table 5).

The same approach applies to non-coding variants of clinical relevance, as illustrated by *HLA-DPB1* permissiveness in unrelated donor hematopoietic cell transplantation ^41^. The non-coding SNP rs2281389 has been associated with acute graft-versus-host disease (GVHD) and is in LD with rs9277534, located in the 3′UTR of *HLA-DPB1*, whose G allele is associated with higher *HLA-DPB1* surface expression and a higher risk of GVHD ^42^. Using the resource, we stratified individuals by rs9277534 genotype (A/A, A/G, G/G) and observed that *HLA-DPB1* allele frequencies differed across genotypes (Supplementary Figure 3). *A*mong the most frequent alleles overall, DPB1*04:01 and DPB1*02:02 were absent in G/G homozygotes, whereas *DPB1*01:01* was more frequent in this group. We also observed population-specific differences in rs9277534 allele frequencies (Supplementary Figure 3). Together, these examples highlight how integrating phased MHC variants and HLA alleles can support the interpretation of disease-associated variants by providing insight into their allelic, haplotypic, and population-specific contexts.

The relationships between SNPs and HLA alleles can also be leveraged to develop HLA imputation models, allowing HLA alleles to be inferred when only SNP genotyping data is available. The integrated HLA and SNP data we report can serve as a reference for imputation models, including for non-classical HLA genes and regulatory regions, as demonstrated in previous studies ^43,44^. This approach could extend the utility of existing GWAS datasets by enabling the investigation of HLA alleles and their association with disease phenotypes in cohorts where direct HLA typing is unavailable ^45^. Our dataset could also support genotype imputation from low-coverage whole-genome sequencing data, potentially facilitating the characterization of MHC variation and subsequent HLA imputation in these samples.

The MHC locus is a key region in medical and evolutionary studies. This study provides a useful, integrated resource for these scenarios. Nevertheless, some challenges remain inherent to short-read sequencing, particularly in resolving large structural variants within the region, which may affect variant detection and phasing accuracy, and in complex intronic segments, especially in *HLA-DRB1* and *HLA-DQB1*, that were excluded from our analysis. In this context, long-read sequencing is likely to improve the resolution of these regions. However, many genomic consortia have generated large short-read sequencing datasets in recent years, and much more data will become available soon (e.g., UK Biobank and the Brazilian Genomas Brasil/Genomas SUS initiatives). The pipeline described here offers a reliable tool for analyzing the MHC region in these datasets.

## ACKNOWLEDGMENTS

This work was supported by Fundação de Amparo à Pesquisa do Estado de São Paulo – FAPESP/Brazil (Grants 2021/14851-9, 2021/03099-4, 2025/11787-9 and 2013/17084-2).

## CONFLICT OF INTEREST STATEMENT

The authors declare no conflicts of interest.

## USE OF ARTIFICIAL INTELLIGENCE

We used Grammarly Pro and Claude to check for grammar and misspellings and to assess text readability.

## AUTHOR CONTRIBUTIONS

ECC and DM conceived and designed the study and obtained financial support for the project. HSA, NSBS, ASM, and JEMN performed experiments, acquired data, performed statistical analysis, interpreted the data, and wrote the manuscript first draft. ECC, NV, and DM revised the manuscript. All authors approved the final version of the manuscript.

## Notes

https://github.com/gembio/mhc_genotype_workflow

### Competing Interest Statement

The authors have declared no competing interest.

