## Supplementary Figures for "A catalog of genetic variation in the MHC region obtained by whole-genome sequencing of public datasets"

**HLA-B**

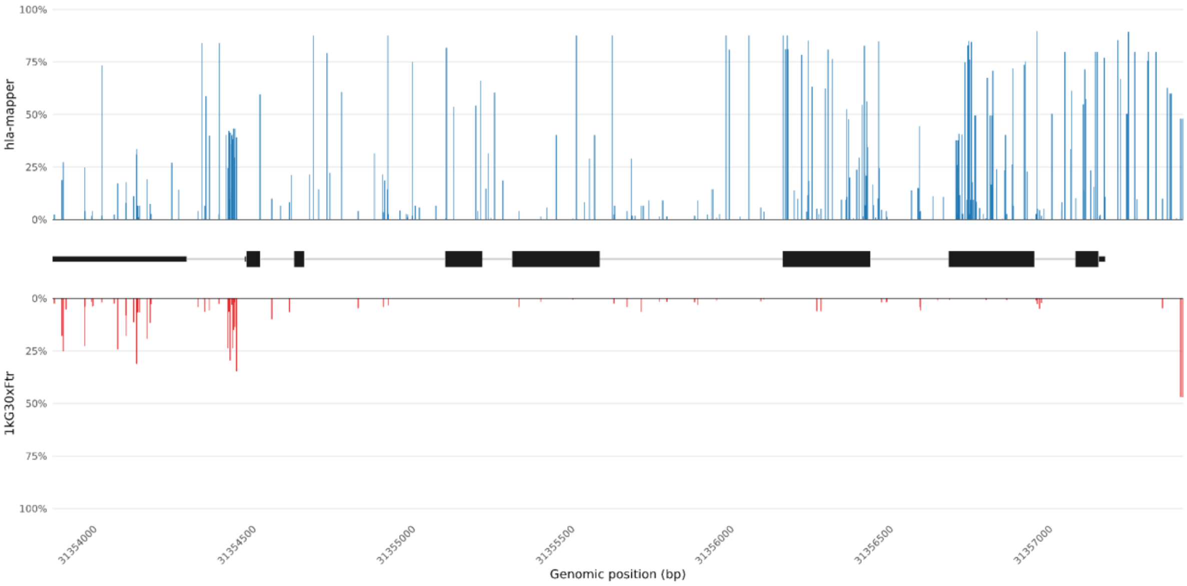

100%
75%
50%
25%
0%
hla-mapper
0%
25%
50%
75%
100%
1kG30xFtr
31354000
31354500
31355000
31355500
31356000
31356500
31357000
Genomic position (bp)


**HLA-C**

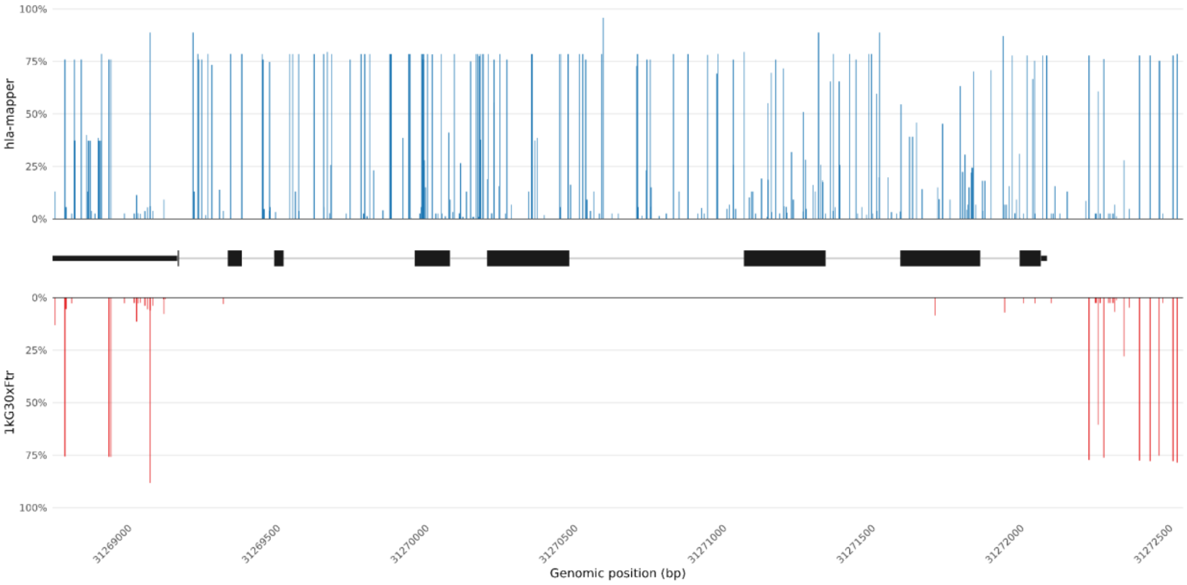

100%
75%
50%
25%
0%
hla-mapper
0%
25%
50%
75%
100%
1kG30xFtr
31269000
31269500
31270000
31270500
31271000
31271500
31272000
31272500
Genomic position (bp)

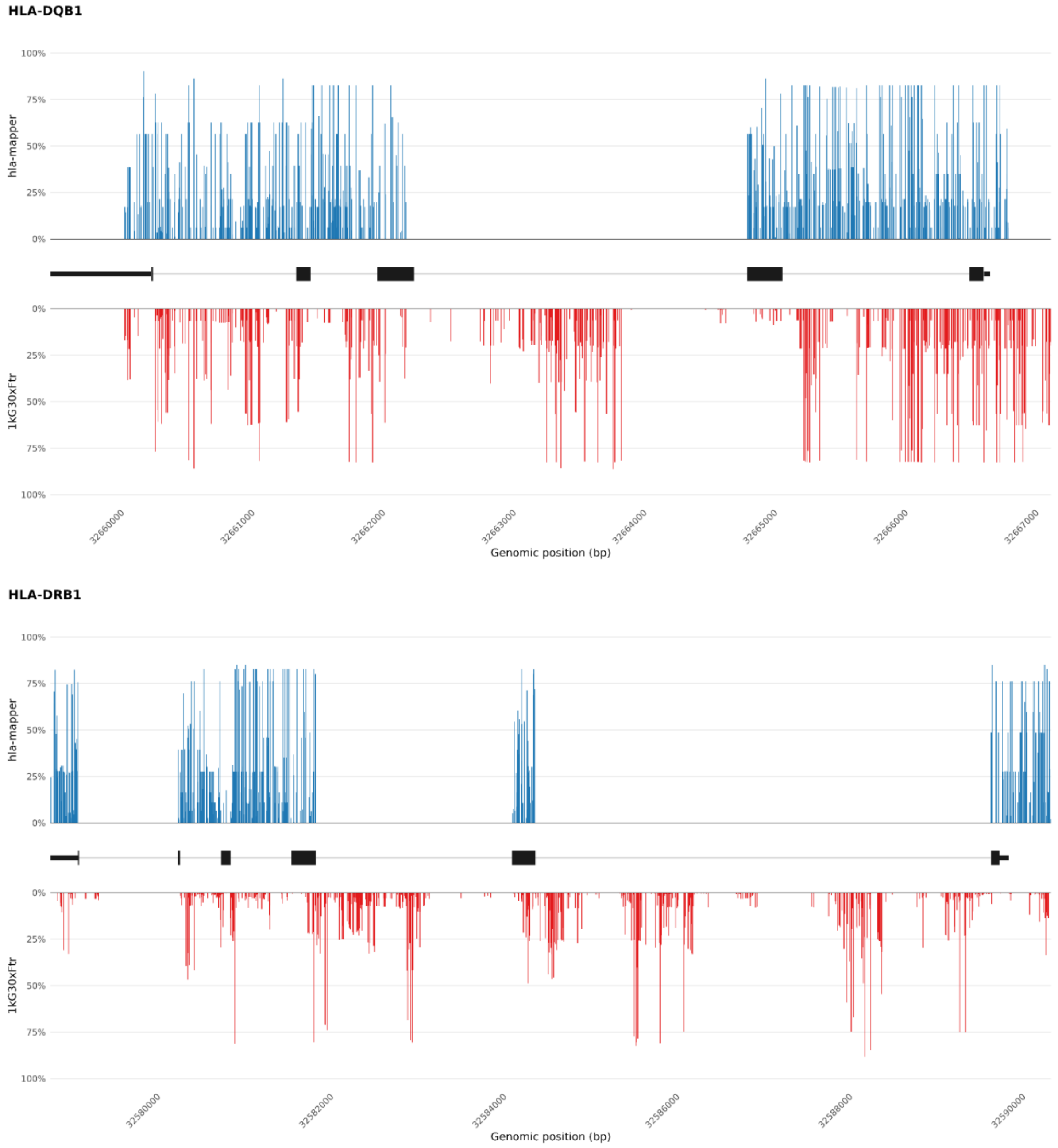


Supplementary Figure 1. Comparison of alternative allele frequencies per genomic position between hla-mapper and the 1000 Genomes VCF (1kG30xFtr) for HLA-B, HLA-C, HLA-DQB1, and HLA-DRB1. Bars represent the cumulative frequency of all alternative alleles at each position. The central panel displays the gene structure, with thick rectangles indicating exons, lines indicating introns, and thin rectangles indicating regulatory regions.

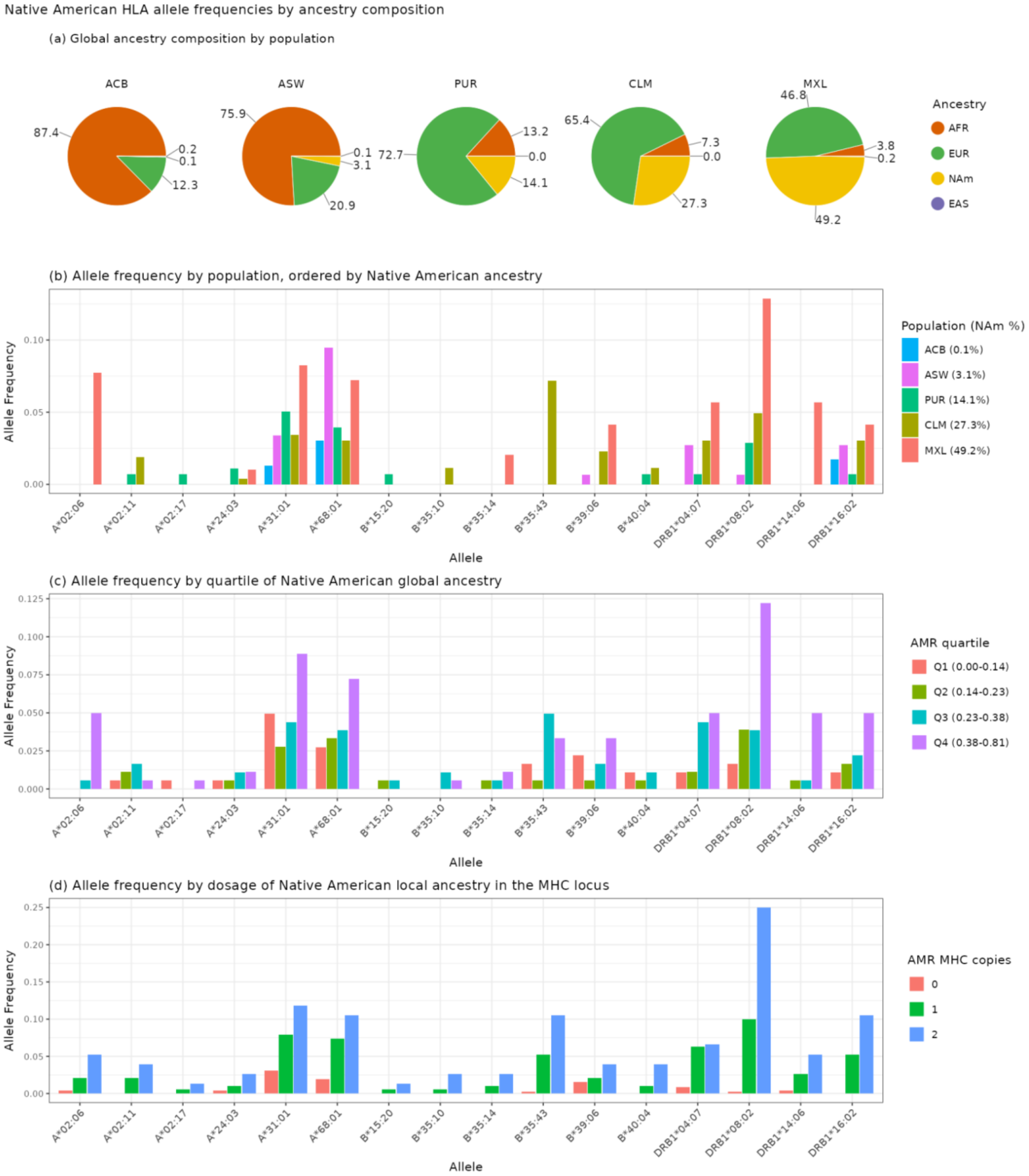


Supplementary Figure 2. Allele frequency distribution of the alleles associated with large frequency differences (LFD), following Single et al. (2020), with a gradient across the number of Native American MHC copies (16 alleles) in: a) Global ancestry composition by admixed populations from the 1000 Genomes cohort (MXL: Mexican Ancestry from Los Angeles USA, PUR: Puerto Ricans, CLM: Colombians, ACB: African Caribbeans, and ASW: Americans of African Ancestry in USA), in b) Allele frequency by population, ordered by Native American ancestry in admixed populations, c) Allele frequency by quartile of Native American Global Ancestry (Q1 less to Q4 more Native American), and d) Allele frequency by dosage of African in the MHC locus (without African ancestry: 0, with one copy of African ancestry: 1, homozygous for Native American ancestry: 2).

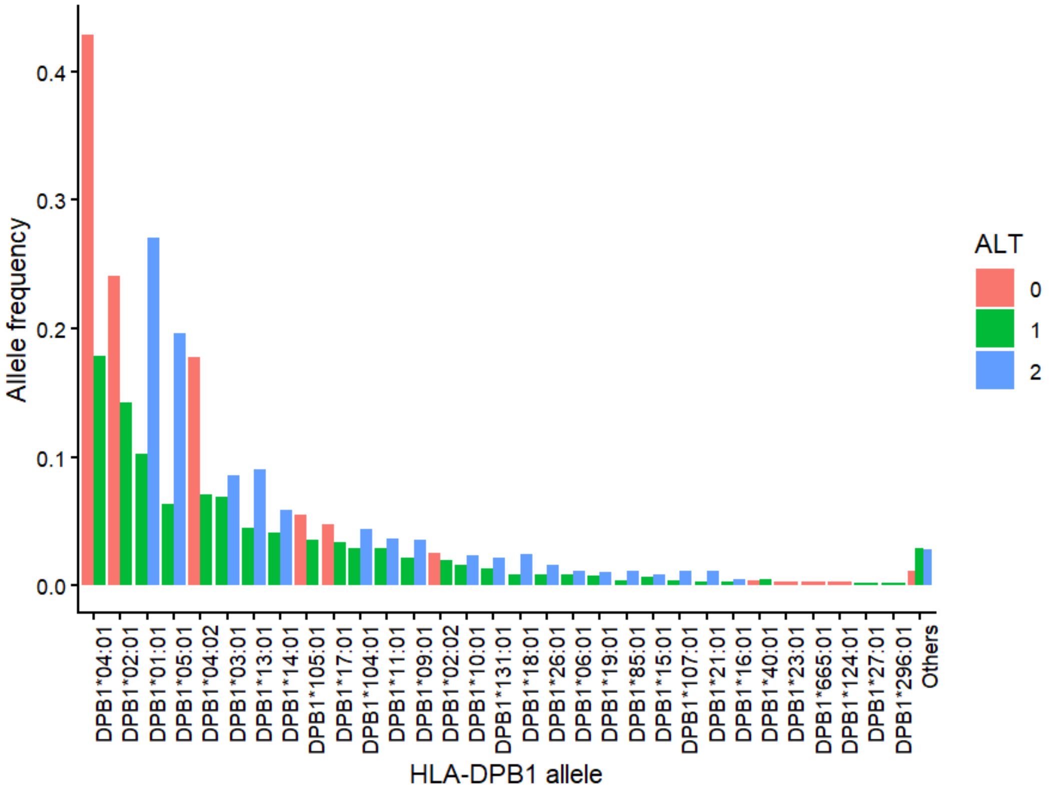


Supplementary Figure 3. HLA-DPB1 allele frequencies according to rs9277534G genotype. HLA-DPB1 allele frequencies according to the number of alternative alleles at the HLA-DPB1 permissiveness SNP rs9277534. Individuals were categorized as 0 (A/A), 1 (A/G), or 2 (G/G) alternative alleles. The category “Others” includes less frequent HLA-DPB1 alleles (n <10).
