## Supplementary Tables for "A catalog of genetic variation in the MHC region obtained by whole-genome sequencing of public datasets"

Supplementary Table 1. Population list of the individuals used in the present study. The first column is the symbol of the population, followed by the specific population name, its continent (Superpopulation), and source (1000 Genomes or HGDP).

| Symbol | Population | Superpopulation | Sample size | Source |
|---|---|---|---|---|
| BIA | Biaka in Central African Republic | Africa | 24 | HGDP |
| MTI | Mbuti in Democratic Republic of Congo | Africa | 10 | HGDP |
| YRN | Yoruba in Nigeria | Africa | 18 | HGDP |
| MAN | Mandenka in Senegal | Africa | 20 | HGDP |
| BAK | Bantu in Kenya | Africa | 10 | HGDP |
| BAA | Bantu in South Africa | Africa | 4 | HGDP |
| SAN | San in Namibia | Africa | 2 | HGDP |
| GWD | Gambian in Gambia | Africa | 178 | 1000genomes |
| ESN | Esan | Africa | 149 | 1000genomes |
| MSL | Mende in Sierra Leone | Africa | 99 | 1000genomes |
| YRI | Yoruba in Ibadan | Africa | 178 | 1000genomes |
| LWK | Luhya in Webuye, Kenya | Africa | 99 | 1000genomes |
| KAR | Karitiana in Brazil | Native America | 9 | HGDP |
| MAY | Maya in Mexico | Native America | 19 | HGDP |
| PIM | Pima in Mexico | Native America | 12 | HGDP |
| SUR | Surui in Brazil | Native America | 6 | HGDP |
| COL | Colombian in Colombia | Native America | 5 | HGDP |
| PEL | Peruvians from Lima, Peru | Native America | 122 | 1000genomes |
| PUR | Puerto Ricans from Puerto Rico | America_Admixed | 139 | 1000genomes |
| CLM | Colombians from Medellin | America_Admixed | 132 | 1000genomes |
| ACB | African Caribbeans in Barbados | America_Admixed | 115 | 1000genomes |
| ASW | Americans of African Ancestry in SW USA | America_Admixed | 74 | 1000genomes |
| MXL | Mexican Ancestry from Los Angeles USA | America_Admixed | 97 | 1000genomes |
| BAL | Balochi in Pakistan | Central South Asia | 22 | HGDP |
| BRH | Brahui in Pakistan | Central South Asia | 23 | HGDP |
| PAT | Pathan in Pakistan | Central South Asia | 22 | HGDP |
| UYG | Uygur in China | Central South Asia | 8 | HGDP |
| HAZ | Hazara in Pakistan | Central South Asia | 18 | HGDP |

| | | | | |
|---|---|---|---|---|
| MKP | Makrani in Pakistan | Central South Asia | 23 | HGDP |
| BUR | Burusho in Pakistan | Central South Asia | 22 | HGDP |
| SIN | Sindhi in Pakistan | Central South Asia | 22 | HGDP |
| KAL | Kalash in Pakistan | Central South Asia | 21 | HGDP |
| JAP | Japanese in Japan | East Asia | 27 | HGDP |
| HAN | Han in China | East Asia | 30 | HGDP |
| CAM | Cambodian in Cambodia | East Asia | 8 | HGDP |
| DAI | Dai in China | East Asia | 5 | HGDP |
| HEZ | Hezhen in China | East Asia | 7 | HGDP |
| MON | Mongolian in China | East Asia | 8 | HGDP |
| YIC | Yi in China | East Asia | 8 | HGDP |
| SHE | She in China | East Asia | 8 | HGDP |
| MIA | Miao in China | East Asia | 8 | HGDP |
| NHA | Northern Han in China | East Asia | 10 | HGDP |
| NAX | Naxi in China | East Asia | 6 | HGDP |
| LAH | Lahu in China | East Asia | 6 | HGDP |
| YAK | Yakut in Siberia | East Asia | 23 | HGDP |
| XIB | Xibo in China | East Asia | 7 | HGDP |
| TUJ | Tujia in China | East Asia | 8 | HGDP |
| ORO | Oroqen in China | East Asia | 7 | HGDP |
| DAU | Daur in China | East Asia | 9 | HGDP |
| TUC | Tu in China | East Asia | 8 | HGDP |
| CHS | Southern Han Chinese | East Asia | 163 | 1000genomes |
| CDX | Chinese Dai in Xishuangbanna | East Asia | 93 | 1000genomes |
| KHV | Kinh in Ho Chi Minh City | East Asia | 122 | 1000genomes |
| CHB | Han Chinese in Beijing | East Asia | 103 | 1000genomes |
| JPT | Japanese in Tokyo | East Asia | 104 | 1000genomes |
| ADY | Adygei in Caucasus, Russia | Europe | 15 | HGDP |
| BER | Bergamo Italian | Europe | 10 | HGDP |
| FRE | French in France | Europe | 24 | HGDP |
| ORC | Orcadian in Orkney | Europe | 13 | HGDP |

| | | | | |
|---|---|---|---|---|
| RUS | Russian in Russia | Europe | 23 | HGDP |
| BAS | Basque in France | Europe | 22 | HGDP |
| TUS | Tuscan in Italy | Europe | 6 | HGDP |
| SAR | Sardinian in Italy | Europe | 24 | HGDP |
| GBR | British in England and Scotland | Europe | 91 | 1000genomes |
| FIN | Finnish | Europe | 99 | 1000genomes |
| IBS | Iberian Population in Spain | Europe | 157 | 1000genomes |
| CEU | Utah Residents with European Ancestry | Europe | 178 | 1000genomes |
| TSI | Toscani in Italia | Europe | 107 | 1000genomes |
| PAL | Palestinian in Central, Israel | Middle East | 43 | HGDP |
| DRU | Druze in Carmel | Middle East | 40 | HGDP |
| MOZ | Mozabite in Mzab, Algeria | Middle East | 26 | HGDP |
| BED | Bedouin in Negev, Israel | Middle East | 44 | HGDP |
| BOU | Bougainville in Bougainville | Oceania | 10 | HGDP |
| PNG | Papuan in New Guinea | Oceania | 14 | HGDP |
| PJL | Punjabi from Lahore | South Asia | 146 | 1000genomes |
| BEB | Bengali from Bangladesh | South Asia | 132 | 1000genomes |
| STU | Sri Lankan Tamil | South Asia | 114 | 1000genomes |
| ITU | Indian Telugu | South Asia | 107 | 1000genomes |
| GIH | Gujarati Indian from Houston, Texas | South Asia | 103 | 1000genomes |

Supplementary Table 2. Number of new alleles and their cumulative frequency (%) for each gene in the overall data and in each continental group. We categorized them as Singleton (S), doubleton (D), and with more than 3 occurrences (>=3). The last line (total) is the proportion of new alleles normalized by the population size.

| Gene | Overall (N=10704) | AFR (N=1582) | AMR_admixed (N=1114) | AMR_nat (N=346) | Brazil (N=2648) | EAS (N=1556) | EUR (N=1538) | Middle East (N=306) | SAS (N=1564) |
|---|---|---|---|---|---|---|---|---|---|
| A | 13 (0.12%) [S=13; D=0; ≥3=0] | 1 (0.06%) [S=1; D=0; ≥3=0] | 0 (0.00%) [S=0; D=0; ≥3=0] | 0 (0.00%) [S=0; D=0; ≥3=0] | 7 (0.26%) [S=7; D=0; ≥3=0] | 3 (0.19%) [S=3; D=0; ≥3=0] | 0 (0.00%) [S=0; D=0; ≥3=0] | 0 (0.00%) [S=0; D=0; ≥3=0] | 2 (0.13%) [S=2; D=0; ≥3=0] |
| B | 12 (0.11%) [S=12; D=0; ≥3=0] | 2 (0.13%) [S=2; D=0; ≥3=0] | 0 (0.00%) [S=0; D=0; ≥3=0] | 0 (0.00%) [S=0; D=0; ≥3=0] | 3 (0.11%) [S=3; D=0; ≥3=0] | 2 (0.13%) [S=2; D=0; ≥3=0] | 3 (0.20%) [S=3; D=0; ≥3=0] | 0 (0.00%) [S=0; D=0; ≥3=0] | 2 (0.13%) [S=2; D=0; ≥3=0] |
| C | 15 (0.14%) [S=15; D=0; ≥3=0] | 2 (0.13%) [S=2; D=0; ≥3=0] | 0 (0.00%) [S=0; D=0; ≥3=0] | 0 (0.00%) [S=0; D=0; ≥3=0] | 4 (0.15%) [S=4; D=0; ≥3=0] | 3 (0.19%) [S=3; D=0; ≥3=0] | 4 (0.26%) [S=4; D=0; ≥3=0] | 0 (0.00%) [S=0; D=0; ≥3=0] | 2 (0.13%) [S=2; D=0; ≥3=0] |
| DMA | 11 (0.21%) [S=6; D=1; ≥3=4] | 4 (0.57%) [S=2; D=0; ≥3=2] | 1 (0.09%) [S=1; D=0; ≥3=0] | 1 (0.58%) [S=0; D=1; ≥3=0] | 1 (0.04%) [S=1; D=0; ≥3=0] | 1 (0.06%) [S=1; D=0; ≥3=0] | 0 (0.00%) [S=0; D=0; ≥3=0] | 0 (0.00%) [S=0; D=0; ≥3=0] | 4 (0.51%) [S=2; D=0; ≥3=2] |
| DMB | 20 (0.53%) [S=11; D=4; ≥3=5] | 3 (0.32%) [S=1; D=2; ≥3=0] | 0 (0.00%) [S=0; D=0; ≥3=0] | 0 (0.00%) [S=0; D=0; ≥3=0] | 3 (0.11%) [S=3; D=0; ≥3=0] | 9 (1.41%) [S=6; D=1; ≥3=2] | 1 (0.07%) [S=1; D=0; ≥3=0] | 1 (0.65%) [S=0; D=1; ≥3=0] | 5 (1.53%) [S=2; D=1; ≥3=2] |
| DOA | 21 (0.30%) [S=14; D=6; ≥3=1] | 7 (0.70%) [S=5; D=1; ≥3=1] | 2 (0.27%) [S=1; D=1; ≥3=0] | 0 (0.00%) [S=0; D=0; ≥3=0] | 6 (0.26%) [S=5; D=1; ≥3=0] | 2 (0.19%) [S=1; D=1; ≥3=0] | 3 (0.26%) [S=2; D=1; ≥3=0] | 1 (0.33%) [S=1; D=0; ≥3=0] | 2 (0.13%) [S=2; D=0; ≥3=0] |
| DOB | 18 (0.23%) [S=15; D=2; ≥3=1] | 3 (0.38%) [S=2; D=0; ≥3=1] | 2 (0.27%) [S=1; D=1; ≥3=0] | 0 (0.00%) [S=0; D=0; ≥3=0] | 5 (0.23%) [S=4; D=1; ≥3=0] | 1 (0.06%) [S=1; D=0; ≥3=0] | 1 (0.07%) [S=1; D=0; ≥3=0] | 0 (0.00%) [S=0; D=0; ≥3=0] | 7 (0.51%) [S=6; D=1; ≥3=0] |
| DPA1 | 6 (0.06%) [S=6; D=0; ≥3=0] | 1 (0.06%) [S=1; D=0; ≥3=0] | 0 (0.00%) [S=0; D=0; ≥3=0] | 0 (0.00%) [S=0; D=0; ≥3=0] | 1 (0.04%) [S=1; D=0; ≥3=0] | 1 (0.06%) [S=1; D=0; ≥3=0] | 1 (0.07%) [S=1; D=0; ≥3=0] | 0 (0.00%) [S=0; D=0; ≥3=0] | 2 (0.13%) [S=2; D=0; ≥3=0] |
| DPB1 | 9 (0.09%) [S=8; D=1; ≥3=0] | 2 (0.13%) [S=2; D=0; ≥3=0] | 0 (0.00%) [S=0; D=0; ≥3=0] | 0 (0.00%) [S=0; D=0; ≥3=0] | 5 (0.23%) [S=4; D=1; ≥3=0] | 0 (0.00%) [S=0; D=0; ≥3=0] | 0 (0.00%) [S=0; D=0; ≥3=0] | 0 (0.00%) [S=0; D=0; ≥3=0] | 1 (0.06%) [S=1; D=0; ≥3=0] |

| | | | | | | | | | |
|---|---|---|---|---|---|---|---|---|---|
| DQA1 | 9 (0.08%) [S=9; D=0; ≥3=0] | 2 (0.13%) [S=2; D=0; ≥3=0] | 0 (0.00%) [S=0; D=0; ≥3=0] | 0 (0.00%) [S=0; D=0; ≥3=0] | 1 (0.04%) [S=1; D=0; ≥3=0] | 3 (0.19%) [S=3; D=0; ≥3=0] | 0 (0.00%) [S=0; D=0; ≥3=0] | 0 (0.00%) [S=0; D=0; ≥3=0] | 3 (0.19%) [S=3; D=0; ≥3=0] |
| DQB1 | 10 (0.10%) [S=9; D=1; ≥3=0] | 1 (0.13%) [S=0; D=1; ≥3=0] | 0 (0.00%) [S=0; D=0; ≥3=0] | 0 (0.00%) [S=0; D=0; ≥3=0] | 7 (0.26%) [S=7; D=0; ≥3=0] | 0 (0.00%) [S=0; D=0; ≥3=0] | 0 (0.00%) [S=0; D=0; ≥3=0] | 0 (0.00%) [S=0; D=0; ≥3=0] | 2 (0.13%) [S=2; D=0; ≥3=0] |
| DRA | 10 (0.13%) [S=8; D=1; ≥3=1] | 2 (0.32%) [S=1; D=0; ≥3=1] | 1 (0.09%) [S=1; D=0; ≥3=0] | 1 (0.29%) [S=1; D=0; ≥3=0] | 1 (0.04%) [S=1; D=0; ≥3=0] | 2 (0.13%) [S=2; D=0; ≥3=0] | 1 (0.07%) [S=1; D=0; ≥3=0] | 0 (0.00%) [S=0; D=0; ≥3=0] | 2 (0.19%) [S=1; D=1; ≥3=0] |
| DRB1 | 42 (0.44%) [S=39; D=2; ≥3=1] | 5 (0.38%) [S=4; D=1; ≥3=0] | 5 (0.45%) [S=5; D=0; ≥3=0] | 2 (0.58%) [S=2; D=0; ≥3=0] | 14 (0.53%) [S=14; D=0; ≥3=0] | 5 (0.32%) [S=5; D=0; ≥3=0] | 1 (0.07%) [S=1; D=0; ≥3=0] | 0 (0.00%) [S=0; D=0; ≥3=0] | 12 (0.83%) [S=11; D=1; ≥3=0] |
| E | 9 (0.11%) [S=6; D=3; ≥3=0] | 3 (0.25%) [S=2; D=1; ≥3=0] | 0 (0.00%) [S=0; D=0; ≥3=0] | 0 (0.00%) [S=0; D=0; ≥3=0] | 3 (0.15%) [S=2; D=1; ≥3=0] | 1 (0.06%) [S=1; D=0; ≥3=0] | 1 (0.13%) [S=0; D=1; ≥3=0] | 0 (0.00%) [S=0; D=0; ≥3=0] | 1 (0.06%) [S=1; D=0; ≥3=0] |
| F | 20 (0.41%) [S=12; D=4; ≥3=4] | 6 (0.95%) [S=2; D=2; ≥3=2] | 1 (0.36%) [S=0; D=0; ≥3=1] | 2 (0.87%) [S=1; D=1; ≥3=0] | 4 (0.23%) [S=3; D=0; ≥3=1] | 1 (0.06%) [S=1; D=0; ≥3=0] | 5 (0.52%) [S=4; D=0; ≥3=1] | 1 (0.33%) [S=1; D=0; ≥3=0] | 3 (0.32%) [S=1; D=2; ≥3=0] |
| G | 27 (0.35%) [S=20; D=5; ≥3=2] | 7 (0.57%) [S=5; D=2; ≥3=0] | 1 (0.18%) [S=0; D=1; ≥3=0] | 1 (0.29%) [S=1; D=0; ≥3=0] | 4 (0.15%) [S=4; D=0; ≥3=0] | 5 (0.32%) [S=5; D=0; ≥3=0] | 1 (0.07%) [S=1; D=0; ≥3=0] | 1 (0.33%) [S=1; D=0; ≥3=0] | 6 (0.64%) [S=4; D=1; ≥3=1] |
| Total | 2.35 (0.21%) [S=1.90; D=0.28; ≥3=0.18] | 3.22 (0.32%) [S=2.15; D=0.63; ≥3=0.44] | 1.17 (0.11%) [S=0.81; D=0.27; ≥3=0.09] | 2.02 (0.16%) [S=1.45; D=0.58; ≥3=0.00] | 2.61 (0.18%) [S=2.42; D=0.15; ≥3=0.04] | 2.51 (0.21%) [S=2.25; D=0.13; ≥3=0.13] | 1.43 (0.11%) [S=1.24; D=0.13; ≥3=0.07] | 1.31 (0.10%) [S=0.98; D=0.33; ≥3=0.00] | 3.58 (0.35%) [S=2.81; D=0.45; ≥3=0.32] |

Supplementary Table 3. New *HLA* non-classical alleles that occurred more than five times in the dataset, and their occurrence counts in each population.

| Gene | Allele | AFR | AAM | NAM | EAS | EUR | MEA | OCE | SAS | BRA |
|---|---|---|---|---|---|---|---|---|---|---|
| **HLA-F** | newprot_1 | - | - | - | - | 4 | - | - | - | 1 |
| **HLA-F** | newprot_4 | 2 | - | - | - | - | - | - | - | 3 |
| **HLA-F** | newprot_12 | 4 | 4 | - | - | - | - | - | - | 1 |
| **HLA-F** | newprot_16 | 5 | - | - | - | - | - | - | - | - |
| **HLA-DMB** | newprot_11 | - | - | - | - | - | - | - | 14 | - |
| **HLA-DMB** | newprot_13 | - | - | - | 10 | - | - | - | 1 | - |
| **HLA-DMB** | newprot_18 | - | - | - | - | - | - | - | 6 | - |
| **HLA-DOA** | newprot_20 | 4 | - | - | - | - | - | - | 1 | 1 |
| **HLA-DOB** | newprot_7 | 4 | 2 | - | - | - | - | - | - | - |

Brazil (BRA), Admixed America (AAM), Native American (NAM), Europe (EUR), Africa (AFR), East Asia (EAS), Central South Asia (SAS), Middle East (MEA), and Oceania (OCE)

Supplementary Table 4. Population-specific relationship between the multiple sclerosis-associated variant rs3135388-A and HLA-DRB1*15:01. Frequencies were calculated using phased haplotypes within each population group. P(DRB1*15:01 | A) represents the proportion of rs3135388-A haplotypes carrying HLA-DRB1*15:01, and P(A | DRB1*15:01) represents the proportion of HLA-DRB1*15:01 haplotypes carrying rs3135388-A. Linkage disequilibrium between the two is reported as $r^2$. EUR, European; EAS, East Asian; SAS, South Asian; AFR, African; AMR_admixed, admixed American; AMR_nat, Native American.

| Population group | rs3135388-A frequency (%) | DRB1*15:01 frequency (%) | P(DRB1*15:01 \| A) (%) | P(A \| DRB1*15:01) (%) | $r^2$ |
| --- | --- | --- | --- | --- | --- |
| EUR | 12.09 | 12.09 | 97.31 | 97.31 | 0.939 |
| Brazil | 5.7 | 5.48 | 90.07 | 93.79 | 0.836 |
| Middle East | 4.9 | 4.58 | 86.67 | 92.86 | 0.796 |
| AMR_admixed | 5.92 | 4.49 | 75.76 | 100 | 0.746 |
| AMR_nat | 1.73 | 1.73 | 100 | 100 | 1 |
| SAS | 1.98 | 10.29 | 100 | 19.25 | 0.176 |
| EAS | 0.51 | 9.06 | 100 | 5.67 | 0.052 |
| AFR | 2.53 | 0.13 | 0 | 0 | 0 |

Supplementary Table 5. HLA-DQB1 alleles observed on rs3135388-A–HLA-DRB1*15:01 haplotypes across population groups. Only phased haplotypes simultaneously carrying the multiple sclerosis-associated rs3135388-A allele and HLA-DRB1*15:01 were considered. For each population group, the table reports the number and frequency of HLA-DQB1 alleles observed on this background, relative to the total number of rs3135388-A–HLA-DRB1*15:01 haplotypes in that group.

| Population group | DRB1 allele | DQB1 allele | Haplotypes (n) | Total haplotypes (n) | Frequency (%) |
| --- | --- | --- | --- | --- | --- |
| AMR_admixed | DRB1*15:01 | DQB1*06:02 | 42 | 50 | 84.00 |
| AMR_admixed | DRB1*15:01 | DQB1*05:02 | 5 | 50 | 10.00 |
| AMR_admixed | DRB1*15:01 | DQB1*03:01 | 1 | 50 | 2.00 |
| AMR_admixed | DRB1*15:01 | DQB1*05:01 | 1 | 50 | 2.00 |
| AMR_admixed | DRB1*15:01 | DQB1*06:03 | 1 | 50 | 2.00 |
| AMR_nat | DRB1*15:01 | DQB1*06:02 | 6 | 6 | 100.00 |
| Brazil | DRB1*15:01 | DQB1*06:02 | 121 | 136 | 88.97 |
| Brazil | DRB1*15:01 | DQB1*05:02 | 6 | 136 | 4.41 |
| Brazil | DRB1*15:01 | DQB1*06:03 | 5 | 136 | 3.68 |
| Brazil | DRB1*15:01 | DQB1*02:01 | 2 | 136 | 1.47 |
| Brazil | DRB1*15:01 | DQB1*03:03 | 1 | 136 | 0.74 |
| Brazil | DRB1*15:01 | newprot_12 | 1 | 136 | 0.74 |
| EAS | DRB1*15:01 | DQB1*06:02 | 8 | 8 | 100.00 |
| EUR | DRB1*15:01 | DQB1*06:02 | 164 | 181 | 90.61 |
| EUR | DRB1*15:01 | DQB1*05:02 | 7 | 181 | 3.87 |
| EUR | DRB1*15:01 | DQB1*06:03 | 5 | 181 | 2.76 |
| EUR | DRB1*15:01 | DQB1*02:02 | 1 | 181 | 0.55 |
| EUR | DRB1*15:01 | DQB1*03:01 | 1 | 181 | 0.55 |
| EUR | DRB1*15:01 | DQB1*03:02 | 1 | 181 | 0.55 |
| EUR | DRB1*15:01 | DQB1*05:03 | 1 | 181 | 0.55 |
| EUR | DRB1*15:01 | DQB1*06:20 | 1 | 181 | 0.55 |
| Middle East | DRB1*15:01 | DQB1*06:02 | 13 | 13 | 100.00 |
| SAS | DRB1*15:01 | DQB1*06:02 | 26 | 31 | 83.87 |
| SAS | DRB1*15:01 | DQB1*05:02 | 4 | 31 | 12.90 |
| SAS | DRB1*15:01 | DQB1*03:03 | 1 | 31 | 3.23 |
