## Supplementary Methods for "A catalog of genetic variation in the MHC region obtained by whole-genome sequencing of public datasets"

### Supplementary Methods 1: Pipeline limitations - genotyping with GATK

After the reads were aligned, we genotyped the data with the Genome Analysis Toolkit (GATK, version 4.5) using the HaplotypeCaller function, a well-known tool to annotate sequencing data. However, errors in genotyping lead to errors in *HLA-DQB1* and *HLA-DRB1* allele calls. We found a genotyping challenge in the region chr6:32664798-32664845 (HLA-DQB1 exon 2) when using the GATK HaplotypeCaller. This issue was specific to individuals carrying the alleles *HLA-DQB1*05:01* and *HLA-DQB1*03:01.* Notably, some SNPs within the *HLA-DQB1*05:01* allele in this region that are present in the alignment data (BAM file) were not correctly genotyped, which hindered the identification of this allele (Figure x). However, it did not occur in samples in which the opposing chromosome did not harbor the *HLA-DQB1*03:01* allele. To address this, we genotyped this region separately, incorporating the *“--assembly-region-padding 200”* parameter. This parameter extends the genomic area GATK analyses by adding 200 base pairs on each side of the target region, effectively resolving the detection issues in the *HLA-DQB1*05:01* allele. To optimize our results, we first used the HaplotypeCaller for the entire MHC region without the *“--assembly-region-padding 200”* parameter because it introduced some noise in the genotyping of other *HLA* genes. We then applied it specifically to the *HLA-DQB1* region, solving this locus error. The final dataset merges the genotyping data from the entire MHC with the enhanced data from the *HLA-DQB1* region.

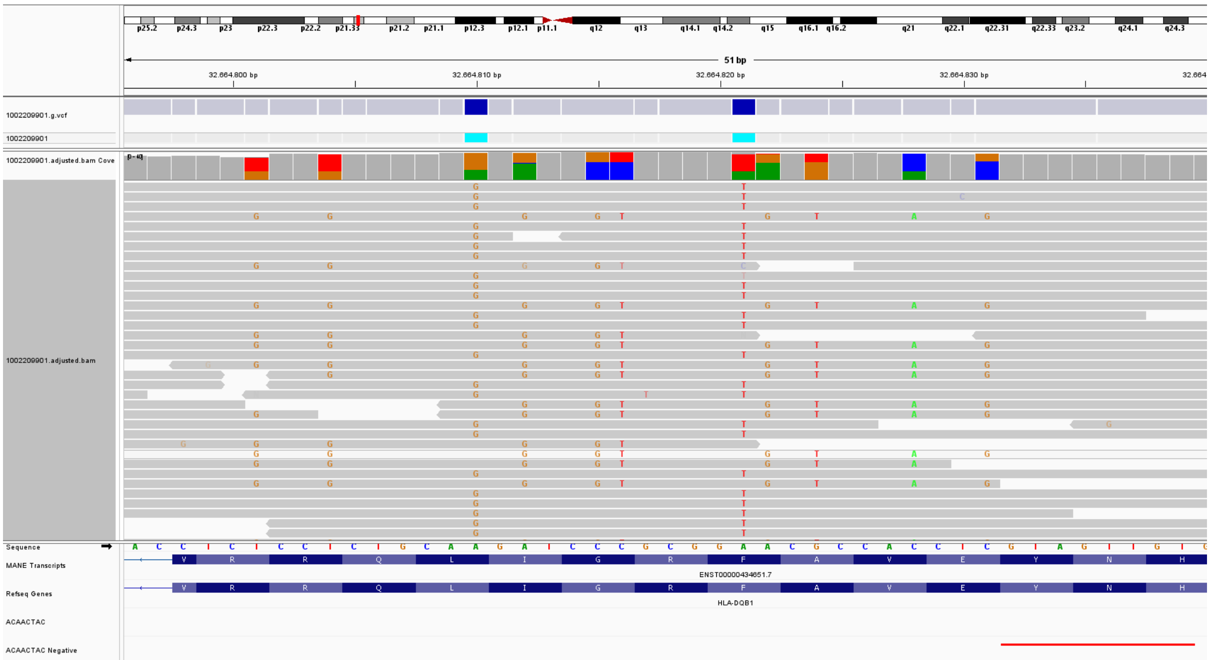


Figure 1. IGV visualization of read alignments for sample HG01879 at exon 2 from the HLA-DQB1 gene. SNPs within the *HLA-DQB1*05:01* allele at this region are present in the alignment data (BAM file - reads in gray), but were not correctly genotyped (read arrow), which hindered the identification of this allele. Only two heterozygosities were genotyped in this region (light blue dots), and the remaining alternative SNPs were not identified.

We also found this problem in chr6:32580249, exon 5 of *HLA-DRB1*. The haplotype caller annotated this SNP in some samples as homozygous, but checking the BAM file, it was clearly a heterozygous site. With this error, some frequent alleles, such as *HLA-DRB1*09:01* and *HLA-DRB1*07:01*, were not being called in some samples. We corrected this SNP annotation by genotyping this SNP separately (parameter -L chr6:32580248-32580250 in GATK Haplotype).

Finally, we manually checked possible new alleles with a high number of occurrences (alleles that appeared more than 5 times in our data). We observed that, in some cases, GATK did not consider alternative SNPs aligned in the BAM file with high quality. Correcting these SNPs, we got the correct HLA allele. Unlike the cases already mentioned, we couldn’t solve these problems by changing GATK parameters, so we manually corrected these genotypes. These genotyping errors encouraged us to test different genotyping tools to compare their performance, and they are being applied in a more recent hla-mapper software release that will be available soon by Erick Castelli’s group.

### Supplementary Methods 2: Pipeline limitations - structural variants

hla-mapper is a powerful tool for realigning short reads within *HLA* genes. However, because it deals with short reads, it also faces challenges with structural variants. There are many large structural variants within the MHC, some in intergenic regions and others in introns. For instance, there are large deletions within the *HLA-DRB1* introns. Regions with known copy number variation are also a problem, because an individual with a large deletion in just one chromosome might be wrongly interpreted as homozygous for all variants within this deleted region. Therefore, after generating the unphased multi-sampled VCF, we removed many regions with known copy number variations and large InDels. The list of regions is provided in a BED file available in the ‘support’ directory of the GitHub repository (https://github.com/gembio/MHC_genotype_workflow/) supplementary information. These regions include introns from *HLA-DRB1* and *HLA-DQB1* genes (chr6:32579105-32580246, chr6:32581839-32584108, chr6:32584379-32589642, chr6:32637541-32641309, chr6:32642254-32642609, chr6:32662249-32664797, chr6:32741526-32745158) and some intergenic regions. Therefore, we do not generate four-field allele calls for class II genes.

Another limitation is that hla-mapper v4 does not provide alignment for *HLA-H*, *HLA-DRB5,* and *HLA-DRB4*, for instance, which present copy number variation.
